# Rational Design and Machine Learning-Guided Engineering of a Hypercompact, PAM-Independent TIGR-Tas For Versatile Genome Engineering and Gene Regulation

**DOI:** 10.64898/2026.12.02.770881

**Authors:** Long T. Nguyen, Elias Issa, Qinhao Cao, Kara M. Gillmann, Yangwode Jing, Xukai Gao, Sabrina C. Solley, Britt Adamson, Jared E. Toettcher, Cameron Myhrvold

**Affiliations:** Omenn-Darling Bioengineering Institute, Princeton University, Princeton NJ 08544, USA; Department of Molecular Biology, Princeton University, Princeton NJ 08544, USA; Department of Chemistry, Princeton University, Princeton NJ 08544, USA; Lewis–Sigler Institute for Integrative Genomics, Princeton University, Princeton NJ 08544, USA; Department of Chemical and Biological Engineering, Princeton University, Princeton NJ 08544, USA

## Abstract

Programmable genome engineering remains constrained by targeting restrictions, delivery constraints, and limited functional versatility. To overcome these constraints, we engineered TIGR–ParTasR, a PAM-independent DNA-targeting system consisting of a 331-amino-acid protein and a 36-nucleotide guide RNA, into a multifunctional platform for genome editing and transcriptional control. Integrating structure-guided design with machine learning-assisted evolution, we developed engineered TasR (eTasR), engineered TIGR-mediated transcriptional interference (eTIGRi), and engineered TIGR-mediated transcriptional activation (eTIGRa), with over twofold average improvements in indel frequency and transcriptional activation for eTasR and eTIGRa, respectively, alongside enhanced transcriptional repression with eTIGRi. High-throughput screening of ∼12,000 guide–target pairs identified position-specific nucleotide preferences and combinatorial sequence interactions associated with TIGR–ParTasR indel efficiency. Biochemical characterization demonstrated improved DNA binding and cleavage kinetics, while the compact architecture enables adeno-associated viral (AAV) delivery and robust transcriptional regulation in mammalian cells. Together, these advances establish TIGR–ParTasR as a highly versatile and therapeutically relevant platform that expands the targeting landscape and functional capabilities of programmable genome engineering.

## Introduction

Programmable genome engineering has transformed the ability to interrogate and manipulate biological systems, creating unprecedented opportunities to treat genetic diseases through targeted modification of DNA sequences and regulation of endogenous gene expression. CRISPR–Cas technologies have enabled precise genome disruption, sequence correction, and transcriptional modulation, with clinical advances establishing the feasibility of genome editing as a therapeutic strategy^1–3^. Beyond permanent modification of the genome, programmable transcriptional activation and repression offer complementary approaches to restoring gene function, modulating disease-associated pathways, and correcting aberrant gene expression without altering the underlying DNA sequence^4–6^. However, translating these capabilities into broadly applicable therapies remains challenging. Many established RNA-guided effectors have restrictive sequence motifs for target recognition and are relatively large, before the addition of functional domains to support distinct editing or regulatory applications. These constraints are particularly consequential for therapeutic delivery where the size and complexity of genome-engineering machinery can determine whether an intervention is technically feasible.

Adeno-associated viruses (AAVs) have emerged as important vehicles for delivering genetic medicines because of their ability to transduce diverse tissues and support sustained transgene expression. Nevertheless, their approximately 4.7-kb packaging capacity imposes a substantial limitation on the delivery of programmable genome-engineering systems^7^. The widely used *Streptococcus pyogenes* Cas9 (SpCas9), comprising 1,368 amino acids, occupies most of this capacity before the addition of promoters, regulatory elements, guide RNA expression cassettes, or accessory effector domains^8,9^. This limitation becomes particularly pronounced for transcriptional regulators, base editors, and other multifunctional systems that require fusion of additional protein domains^10–13^. Although split-protein architectures and dual-AAV delivery strategies can accommodate larger constructs, they introduce additional requirements for vector co-delivery and intracellular reconstitution^10,12,14^. Consequently, the development of compact, highly active, and multifunctional RNA-guided effectors remains an important priority for advancing programmable genetic medicines.

The search for smaller genome-engineering systems has uncovered a diverse repertoire of RNA-guided nucleases beyond canonical CRISPR–Cas9. Miniature Cas12f effectors, TnpB nucleases, and other compact RNA-guided systems have demonstrated that programmable DNA cleavage can be achieved using substantially smaller proteins^15–17^. Protein engineering has further improved the activity of several of these systems in mammalian cells, enabling efficient genome editing and, in selected cases, AAV-mediated delivery^16–18^. However, miniaturization alone does not resolve all limitations of existing technologies. Many compact nucleases exhibit relatively low native activity or retain requirements for protospacer-adjacent motifs (PAMs) or target-adjacent motifs (TAMs), restricting the genomic sequences that can be targeted^18–20^. These sequence constraints can be especially limiting when the desired intervention must occur within a narrowly defined regulatory element, pathogenic variant, or genomic region with unfavorable nucleotide composition^21,22^. An ideal programmable DNA-targeting system would therefore combine a compact protein and guide RNA architecture with high activity, broad targeting accessibility, and the versatility to support both permanent genome modification and reversible transcriptional regulation.

The recent discovery of tandem interspaced guide RNA (TIGR)–TIGR-associated protein (Tas) systems introduced a mechanistically distinct family of RNA-guided DNA-targeting effectors with several of these desirable properties. Identified through computational mining of prokaryotic and viral genomes, TIGR–Tas systems comprise compact proteins associated with tandem interspaced guide RNA arrays^23^. Unlike conventional CRISPR guide RNAs, which typically recognize a contiguous sequence on one DNA strand, mature TIGR guide RNAs (tigRNAs) contain two targeting segments that recognize complementary sequences on opposing strands of double-stranded DNA. In the TasR (Tas-RuvC) family, a compact RuvC-containing effector assembles into a dimeric ribonucleoprotein complex that mediates programmable DNA recognition and cleavage without a strict PAM requirement. The system’s unusual bipartite recognition mechanism, coupled with its compact architecture and efficient guide RNA array processing in mammalian cells^23,24^, distinguishes TIGR–TasR from established CRISPR-associated nucleases and offers an alternative framework for programmable DNA targeting.

Initial studies established the biochemical activity of TIGR–Tas effectors and demonstrated that selected TasR orthologs, such as ParTasR, could mediate targeted DNA cleavage in human cells^23^. Subsequent structural and mechanistic investigations have begun to elucidate the molecular basis of tigRNA maturation, dual-strand target recognition, and coordinated DNA cleavage^25–27^. These studies have revealed the importance of guide architecture, RNA–DNA heteroduplex formation, and conformational transitions during target engagement, while highlighting the distinctive molecular organization of TIGR–Tas ribonucleoprotein complexes. The compact DNA-binding scaffold has also been repurposed for transcriptional regulation. In particular, the recently developed TIGRa system demonstrated that catalytically inactive TasR can recruit transcriptional activation domains to endogenous promoters, support multiplexed gene activation, and enable single-AAV delivery, including therapeutic activity in an experimental model of retinal injury^24^. Together, these advances establish TIGR–Tas as a promising new class of programmable DNA-targeting technologies.

Despite this rapid progress, several technological challenges must be resolved before TIGR–TasR can be developed into a robust genome-engineering tool. The low indel efficiency of native TasR at many mammalian genomic loci limits its practical utility, and the sequence and structural determinants governing efficient cleavage remain poorly defined. Moreover, the dimeric organization and dual-strand recognition mechanism of TasR create a complex engineering landscape in which individual amino acid substitutions may influence nucleic acid engagement, subunit assembly, catalytic activity, or the accessibility of fused regulatory domains. Whether protein engineering can identify broadly effective variants for distinct molecular applications, while retaining the advantages of compactness and PAM-independent targeting, remains unresolved. Addressing these challenges requires approaches that integrate structural information, experimental measurements, and systematic exploration of protein and target sequence space. Recent advances in protein language models and machine learning-guided directed evolution provide an opportunity to accelerate this process by prioritizing beneficial mutations from limited experimental datasets^28^.

Here, we combine structure-guided rational design with machine learning-assisted protein engineering to systematically optimize ParTasR, a hypercompact TIGR-associated system comprising a 331-amino-acid nuclease and a 36-nucleotide tigRNA. We identify engineered variants that enhance indel efficiency by 2.5-fold and demonstrate improved DNA cleavage kinetics and target engagement. By evaluating engineered proteins across diverse endogenous loci and functional architectures, we identify widely applicable variants for DNA cleavage, transcriptional interference, and transcriptional activation. Furthermore, high-throughput profiling of 11,998 tigRNA–target pairs reveals sequence-dependent determinants of indel efficiency and provides a framework for understanding the targeting preferences of this PAM-independent system. Finally, we demonstrate the compatibility of engineered TIGR–TasR with single-vector AAV delivery for robust regulation of endogenous gene expression. Together, our findings establish a systematic engineering framework for TIGR–TasR and expand the capabilities of this compact DNA-targeting system toward versatile and therapeutically relevant genome manipulation.

## Results

### Structure-guided and machine learning-assisted engineering enhances the genome-editing activity of compact TasR

The TIGR–TasR system is a compact RNA-guided DNA-targeting platform with a distinctive bipartite target recognition mechanism. Unlike CRISPR-associated nucleases that employ a contiguous guide sequence to recognize a single DNA strand, TasR utilizes a 36-nucleotide tigRNA containing two 9-nucleotide targeting segments that recognize complementary sequences on opposing strands of the target double-stranded DNA (dsDNA) (Fig. 1a)^23^. Target recognition is mediated by a TasR homodimer, in which the two protein subunits assemble with tigRNA and target DNA to form a functional ribonucleoprotein complex. Notably, ParTasR comprises only 331 amino acids, making it substantially smaller than commonly used CRISPR effectors, including SpCas9, AsCas12a, and LwaCas13a (>1000 aa)^9,29–31^. Its compact protein architecture, together with the unusually short 36-nucleotide tigRNA, distinguishes TasR from other programmable nucleases and offers a potentially advantageous platform for applications requiring constrained delivery capacity (Fig. 1b). However, the indel efficiency of wild-type ParTasR remains limited, and its homodimeric architecture presents additional challenges for protein engineering, as efficient DNA recognition and cleavage may require coordinated interactions between the two protein subunits. These limitations underscore the need to develop engineered ParTasR variants with enhanced activity in mammalian cells.

**Figure 1.**
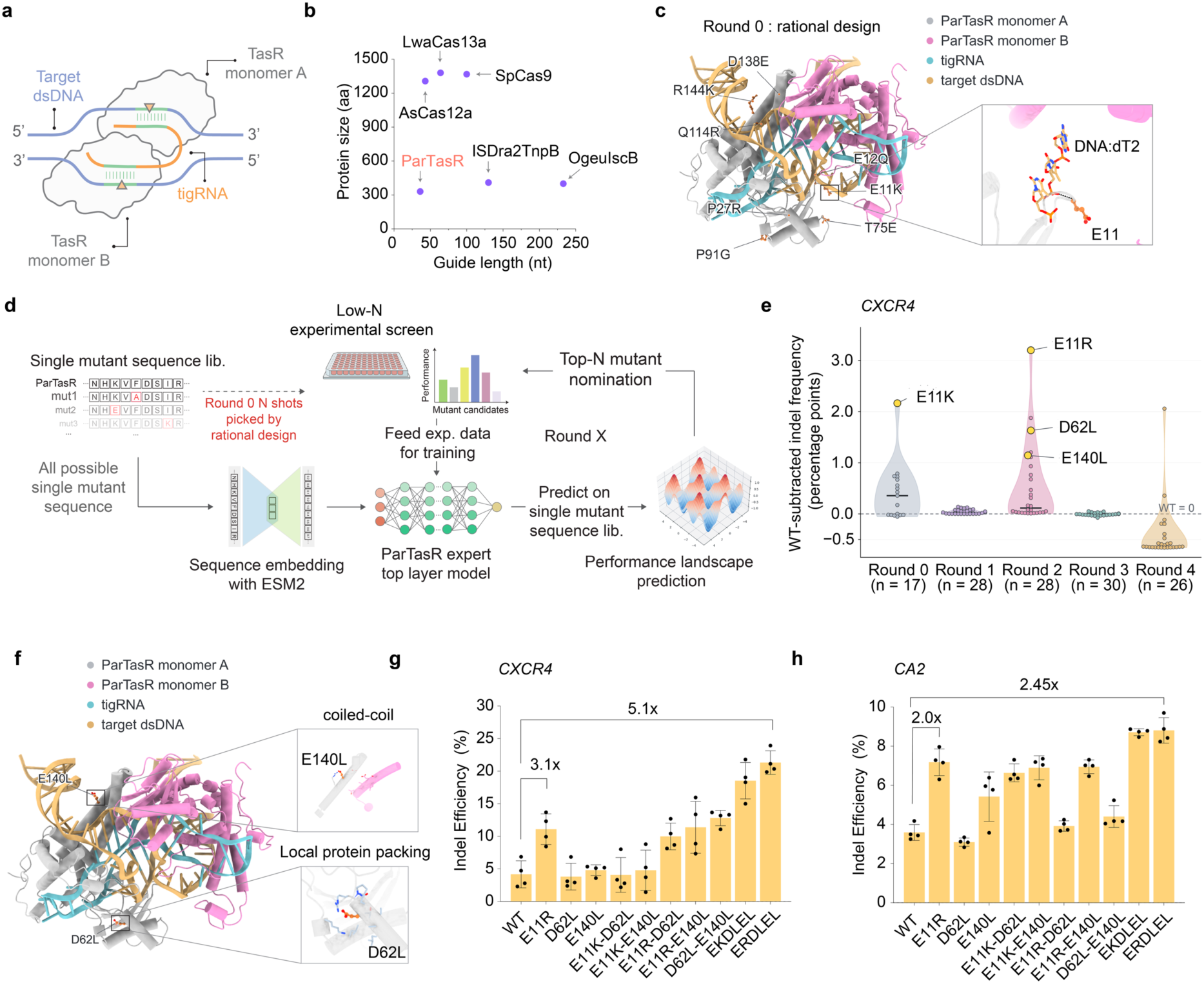
Structure-guided rational design and machine learning-assisted engineering of a compact TIGR–TasR genome-editing system. (**a**) Schematic representation of the TIGR–TasR ribonucleoprotein complex, comprising a TasR homodimer and a 36-nucleotide tigRNA that recognizes opposing strands of target double-stranded DNA (dsDNA) through two 9-nucleotide targeting segments. (**b**) Comparison of protein size (amino acids, aa) and guide RNA length (nucleotides, nt) among representative programmable nucleases, including ParTasR (331 aa), SpCas9, AsCas12a, LwaCas13a, ISDra2TnpB and OgeuIscB, highlighting the compact architecture of ParTasR and its short guide RNA. (**c**) Structure-guided rational design of ParTasR variants (round 0). An AlphaFold2-predicted apo ParTasR structure was superimposed onto the experimentally determined TaTasR–tigRNA–dsDNA structure (PDB: 9MTY) to identify candidate residues potentially involved in nucleic acid recognition, protein stability and conformational dynamics. Selected substitutions are indicated. The magnified view highlights the predicted proximity of ParTasR residue E11 to the phosphate backbone near the second nucleotide of the target DNA strand (approximately 2.7 Å in the aligned model), motivating the E11K substitution to potentially enhance electrostatic interactions with DNA. Residue–DNA proximity and proposed interactions are model-derived hypotheses rather than experimentally resolved contacts in ParTasR. (**d**) Schematic of the iterative EvolvePro-guided protein engineering workflow. An initial library of rationally designed single-amino-acid substitutions (round 0) was experimentally screened for genome-editing activity. Experimental measurements were integrated with ESM2-derived protein sequence embeddings to train a predictive model, which was subsequently used to estimate the mutational fitness landscape and nominate candidate substitutions for successive rounds of experimental validation and model refinement. (**e**) Genome-editing performance of ParTasR single-amino-acid variants across five screening rounds (rounds 0–4), measured at the endogenous *CXCR4* locus. Editing improvements are plotted as the indel frequency of the mutant minus the indel frequency of wild-type (WT) ParTasR, in percentage points. Each point represents an individual variant; violin plots illustrate the distribution of editing improvements within each round. The number of variants evaluated in each round is indicated below the corresponding distribution. E11K was identified during rational design (round 0), whereas E11R, D62L and E140L emerged as beneficial substitutions during round 2. Subsequent rounds did not yield further consistent improvements. (**f**) Structural mapping of selected beneficial substitutions onto the modeled ParTasR–tigRNA–dsDNA complex. E140L is located within a predicted coiled-coil region, whereas D62L is positioned in a region potentially involved in local protein packing. Enlarged views highlight the structural environments of these residues. Proposed effects on protein conformation and stability are hypotheses derived from structural modeling. (**g-h**) indel efficiencies of individual and combinatorial ParTasR variants at the endogenous *CXCR4* (g) and *CA2* (h) loci, quantified by targeted amplicon sequencing. Combinations of E11K or E11R with D62L and E140L were evaluated to determine whether beneficial substitutions could further enhance editing activity. Selected combinatorial variants achieved up to 5.1-fold (g) and 5.6-fold (h) higher indel frequencies than WT ParTasR. Bars represent mean indel efficiencies, with individual n = 2-4 replicate measurements shown as dots and error bars.

To enhance the genome-editing performance of ParTasR, we first employed a structure-guided rational engineering strategy to identify amino acid substitutions potentially involved in nucleic acid recognition, protein conformational dynamics, and catalytic activity. In the absence of an experimentally determined structure of ParTasR in complex with its cognate tigRNA and target DNA, we first generated a three-dimensional model of apo ParTasR using AlphaFold2^32^. To infer the potential arrangement of ParTasR residues relative to nucleic acids, we structurally superimposed the predicted ParTasR model onto the experimentally resolved cryo-electron microscopy structure of the homologous TaTasR–tigRNA–dsDNA ternary complex (PDB: 9MTY)^23^. This approach used the conserved protein architecture as a structural reference to approximate the positions of ParTasR residues relative to the tigRNA, target DNA, and putative intersubunit interfaces, while recognizing that the apo and nucleic acid-bound conformations may differ. Guided by this comparative structural analysis, we prioritized substitutions predicted to modulate electrostatic interactions with nucleic acids, local protein packing, conformational flexibility, or the catalytic environment. Candidate substitutions were selected based on these design principles, with representative variants including: P91G, designed to increase flexibility within a putative hinge region; T75E, designed to stabilize electrostatic interactions; D138E, designed to enhance divalent metal coordination within the putative catalytic center; and E11K, designed to stabilize the predicted DNA-binding interface. E11K was of particular interest because structural alignment placed residue E11 within direct contact distance (∼2.7 Å) of the 5’-phosphate of nucleotide 2 on the target strand (Fig. 1c). Hypothesizing that the native glutamate exerts local electrostatic repulsion against polyanionic DNA, we substituted it with lysine to reverse the charge. We reasoned that this would introduce favorable electrostatic contacts to stabilize the TasR–tigRNA–DNA complex, thereby improving the efficiency of DNA cleavage. These structure-informed hypotheses guided the selection of our initial mutant library for experimental evaluation.

We evaluated the rationally designed substitutions by measuring indel generation at the endogenous *CXCR4* locus using targeted amplicon sequencing. Consistent with this structure-guided hypothesis, E11K emerged as one of the most effective substitutions in the initial rational-design screen, designated round 0, increasing indel frequency at *CXCR4* relative to wild-type ParTasR (Fig. S1). Although this improvement did not directly establish enhanced DNA-binding affinity, it provided functional evidence that engineering the electrostatic environment at the predicted protein–DNA interface could improve TasR-mediated genome editing.

To extend our analysis beyond rationally selected residues, we sought to systematically explore the broader ParTasR mutational landscape using a machine learning-assisted protein engineering strategy. To this end, we implemented EvolvePro^28^, an iterative machine learning-guided protein engineering framework that integrates protein sequence representations with experimentally measured functional activity (Fig. 1d). The round 0 dataset generated from rationally designed mutants was used to train an initial predictive model incorporating protein sequence embeddings derived from ESM2. The trained model was subsequently used to predict the functional consequences of single amino acid substitutions across the ParTasR sequence and nominate candidates for experimental testing. Following each experimental round, measured indel efficiencies were incorporated into the training dataset to update the model and guide subsequent mutant selection. This iterative design–build–test–learn strategy enabled exploration of a broader sequence landscape while limiting the number of variants requiring experimental characterization.

Across five screening rounds, including the initial rational-design round, we observed considerable variability in the distribution of variant activities across rounds (Fig. 1e). To account for variability in baseline indel efficiency across screening experiments, we quantified mutant performance as the absolute difference in indel frequency relative to wild-type ParTasR measured under the corresponding experimental conditions, expressed in percentage points. Although round 0 identified E11K as an effective substitution, the first machine learning-guided round yielded no substantial improvements over wild-type ParTasR. In contrast, round 2 identified several additional beneficial substitutions, including E11R, D62L, and E140L. Among these, E11R exhibited the strongest improvement at *CXCR4*, increasing indel frequency by approximately 3.2 percentage points relative to wild-type ParTasR. Notably, E11R introduced an arginine at the same position targeted by the rationally designed E11K substitution, independently reinforcing the importance of residue E11 for ParTasR activity. The identification of two distinct positively charged substitutions at this position suggested that altering the local electrostatic environment may be beneficial for target recognition or ribonucleoprotein function. D62L and E140L also emerged as promising candidates, with improvements of approximately 1.6 and 1.1 percentage points, respectively. However, subsequent rounds failed to identify additional substitutions that consistently exceeded the performance of the round 2 hits. Indeed, rounds 3 and 4 showed little improvement or reduced activity relative to wild-type ParTasR, indicating that the single-mutant optimization campaign had reached a performance plateau under the experimental conditions tested. We therefore prioritized E11R, D62L, and E140L for further characterization and combinatorial engineering. The differences in variant performance across screening rounds may reflect several factors, including limitations in the predictive accuracy of the machine learning model, experimental variability between rounds, and differences in baseline wild-type editing activity that influence the magnitude of WT-subtracted indel frequencies. Consequently, the absence of consistent improvements in subsequent rounds does not necessarily indicate that ParTasR had reached an intrinsic performance plateau.

To investigate the potential structural contributions of these substitutions, we mapped the identified mutations onto the modeled ParTasR–tigRNA–dsDNA complex (Fig. 1c,f). D62L replaced a negatively charged residue with a hydrophobic leucine in a region where altered local protein packing could influence structural stability or conformational dynamics. E140L was positioned within a predicted coiled-coil region, suggesting that this substitution might influence the organization or flexibility of the ParTasR dimer. Given the requirement for coordinated recognition of opposing DNA strands by the two TasR subunits, changes in dimer conformation or intersubunit communication could potentially influence the formation of a cleavage-competent complex. Although these structural observations provide plausible explanations for the improved activities of the engineered variants, the precise molecular effects of individual substitutions remain to be experimentally determined.

Having identified substitutions with potentially distinct structural and functional contributions, we next investigated their combined effects on indel efficiency. We evaluated a panel of individual and combinatorial ParTasR variants at two endogenous genomic loci, *CXCR4* and *CA2* (Fig. 1g,h). At *CXCR4*, wild-type ParTasR exhibited an indel frequency of approximately 4%, whereas the engineered variants displayed a range of indel efficiencies, with the highest observed activity reaching approximately 21%, corresponding to a 5.1-fold improvement over wild-type ParTasR (Fig. 1g). At *CA2*, engineered ParTasR variants also exhibited enhanced editing relative to wild-type ParTasR, although the magnitude and relative ranking of variant activities differed between the two genomic targets. Wild-type ParTasR produced approximately 3.5% indels, while the highest observed indel efficiencies approached 9%, corresponding to a 2.45-fold improvement over wild-type ParTasR (Fig. 1h). Importantly, not all mutation combinations outperformed their constituent single substitutions, indicating that the functional consequences of combining mutations were dependent on both the specific substitutions and the genomic target. These observations highlight the context-dependent effects of protein engineering on ParTasR-mediated genome editing.

Collectively, these findings establish an integrated structure-guided and machine learning-assisted strategy for engineering the compact TIGR nuclease ParTasR. Initial rational design identified E11K as a beneficial substitution, while subsequent EvolvePro-guided optimization revealed E11R, D62L, and E140L as additional candidates with improved activity. The convergence of rational design and machine learning on substitutions at residue E11 highlights the importance of this region for TasR function, whereas the identification of D62L and E140L suggests that modifications affecting protein packing and conformational dynamics may provide complementary routes to improved activity. Although iterative single-mutant optimization reached a plateau after round 2, combinatorial engineering enabled further improvements, yielding up to approximately 5.1-fold and 2.45-fold increases in indel efficiency at *CXCR4* and *CA2*, respectively. Together, these results demonstrate that targeted protein engineering can substantially improve the activity of compact TasR and establish a set of engineered variants for subsequent biochemical characterization and programmable genome-editing applications.

### Expanded evaluation across endogenous loci identifies E11R/E140L as the optimal engineered TasR variant

While the E11R/D62L/E140L triple mutant substantially boosted editing at *CXCR4* and *CA2*, we investigated whether these gains would generalize across a broader spectrum of sequence and genomic contexts. We therefore assembled a comprehensive panel of 40 endogenous target sites spanning 10 distinct genes (with four independent tigRNAs per gene, each targeting within the same 300 bp region). For each target, we co-transfected HEK293T cells with two plasmids encoding CMV-driven ParTasR (wild-type or engineered) and a human U6-driven tigRNA. Each ParTasR construct also incorporated an N-terminal HA epitope tag and a nuclear localization signal (NLS) to enable protein detection and nuclear import (Fig. 2a). To rule out the possibility that differences in indel efficiency were driven by altered protein expression, we performed Western blot analysis of transfected HEK293T cells using an anti-HA antibody. Wild-type ParTasR, the single variants (E11K, E11R, D62L, E140L), and their combinatorial derivatives exhibited comparable steady-state expression (Fig. 2b), indicating that editing differences reflect intrinsic changes in variant function rather than protein abundance.

**Figure 2.**
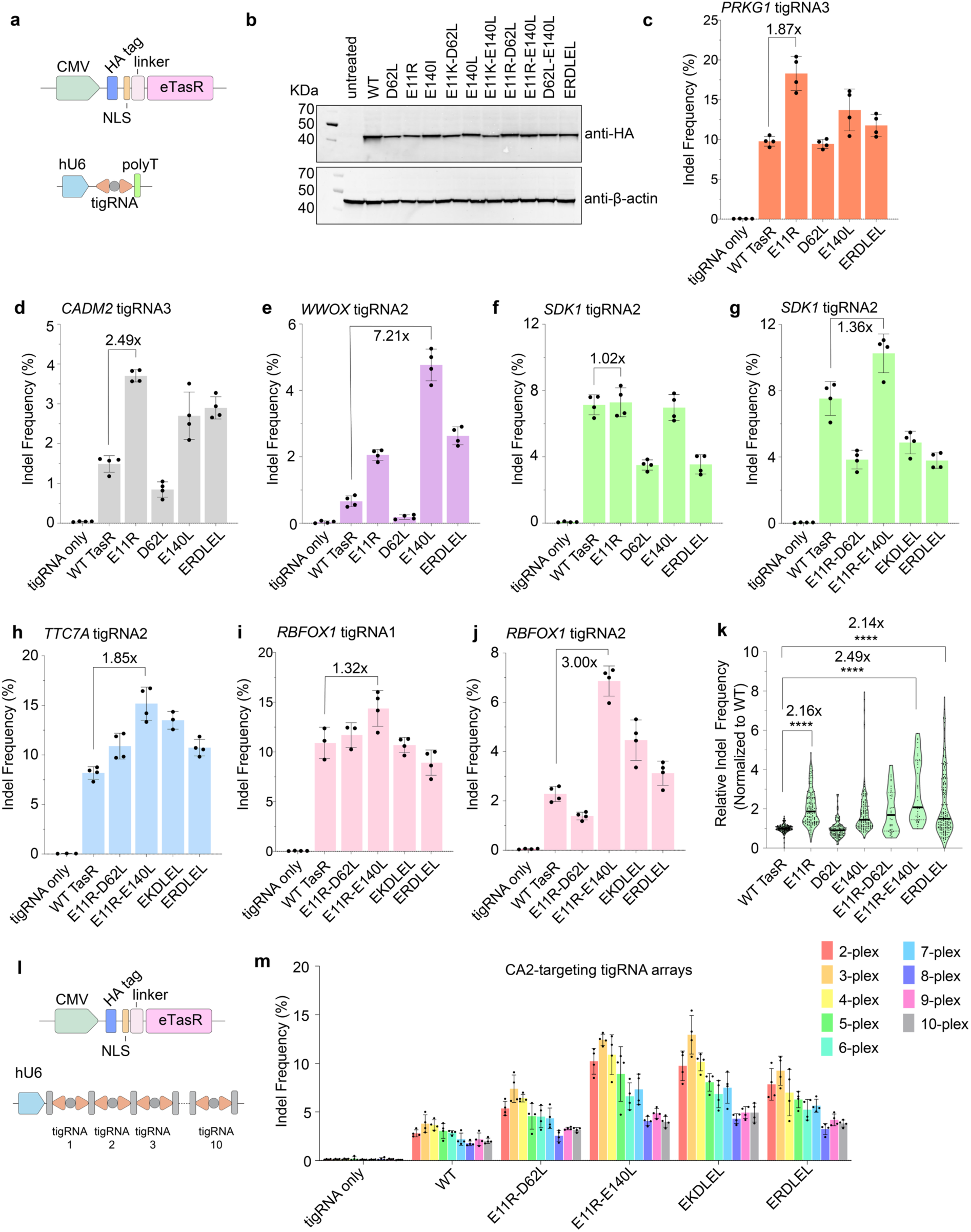
Expanded evaluation of engineered ParTasR variants across endogenous genomic loci identifies E11R/E140L as a broadly effective genome editor. (**a**) Schematic of the dual-plasmid expression system used to evaluate genome-editing activity in HEK293T cells. Wild-type (WT) or engineered ParTasR variants were expressed from a cytomegalovirus (CMV) promoter-driven plasmid containing a nuclear localization signal (NLS), HA epitope tag and linker. A second plasmid expressed the corresponding tigRNA under the control of a human U6 (hU6) promoter, followed by a poly(T) transcription termination sequence. (**b**) Representative western blot analysis of WT ParTasR and engineered variants expressed in HEK293T cells. TasR proteins were detected using an anti-HA antibody, with β-actin serving as a loading control. Comparable steady-state protein expression was observed among WT TasR and the engineered variants, suggesting that differences in indel efficiency were unlikely to be primarily attributable to substantial differences in protein abundance. (**c–f**), indel efficiencies of WT TasR, single mutants (E11R, D62L, and E140L), and the E11R/D62L E140L triple mutant (ERDLEL) compared with tigRNA-only control at the endogenous *PRKG1* tigRNA3 (**c**), *CADM2* tigRNA3 (**d**), *WWOX* tigRNA2 (**e**), and *SDK1* tigRNA2 (**f**) loci. Indel frequencies were quantified by targeted amplicon sequencing and expressed as the percentage of reads containing insertions or deletions (indels). Relative to WT TasR, E11R increased indel efficiency by 1.87-fold at *PRKG1* tigRNA3 (**c**) and 2.49-fold at *CADM2* tigRNA3 (**d**), E140L increased editing by 7.21-fold at *WWOX* tigRNA2 (**e**), and E11R performed comparably to WT TasR (1.02-fold) at *SDK1* tigRNA2 (**f**). (**g-j**) indel efficiencies of WT TasR, double mutants (E11R–D62L and E11R–E140L), and triple mutants (E11K/D62L/E140L [EKDLEL] and ERDLEL) compared with a tigRNA-only control at the endogenous *SDK1* tigRNA2 (**g**), *TTC7A* tigRNA2 (**h**), *RBFOX1* tigRNA1 (**i**), and *RBFOX1* tigRNA2 (**j**) loci.The E11R– E140L double mutant enhanced indel formation by 1.36-fold (**g**), 1.85-fold (**h**), 1.32-fold (**i**), and 3.00-fold (**j**), respectively, relative to WT TasR, whereas D62L-containing double and triple mutants generally diminished indel efficiency relative to E11R–E140L. (**k**) Aggregate comparison of genome-editing performance across endogenous target sites. Indel frequencies were normalized to the corresponding WT TasR control to account for differences in baseline editing activity among genomic loci. Violin plots show the distributions of relative indel efficiencies for each engineered variant. E11R, E11R/E140L and E11R/D62L/E140L exhibited 2.16-fold, 2.49-fold and 2.14-fold relative indel efficiencies respectively compared with WT TasR using a Type III two-way additive ordinary least squares model (indel efficiency ∼ Mutant + Locus) treating genomic locus as a blocking factor to control for subset selection and baseline activity differences. Pairwise comparisons against WT TasR were conducted using treatment contrasts with Holm correction for multiple hypothesis testing. Statistical significance is denoted by ****P < 0.0001. (**l**) Schematic of the multiplexed tigRNA expression platform. WT or engineered TasR was expressed from a CMV-driven plasmid containing an NLS and HA epitope tag, while multiple tigRNAs. (**m**) Indel efficiencies of WT TasR and engineered variants (E11R–D62L, E11R–E140L, E11K–D62L–E140L, and E11R–D62L– E140L) at the endogenous *CA2* locus using tigRNA arrays of increasing length (2–10-plex). Indel frequencies were quantified to assess the effects of tigRNA multiplexing on genome-editing activity across TasR variants. Individual data points represent independent replicates; bars indicate mean values, and error bars indicate ±SD.

Across this panel, indel efficiencies were quantified by targeted amplicon sequencing and expressed as the percentage of reads containing insertions or deletions. We first evaluated the efficacy of the single mutants (E11R, D62L, E140L) alongside wild-type ParTasR and the E11R/D62L/E140L triple mutant (representative endogenous targets shown in Fig. 2c-f). Consistent with strong target-site dependence, both baseline wild-type activity and the relative performance of engineered mutants varied substantially across genes and individual target sites within the same locus. The E11R and E140L mutants frequently boosted indel efficiency over wild-type ParTasR, with E11R emerging as the strongest single mutant, achieving 1.87-fold and 2.49-fold improvements at *PRKG1* tigRNA3 and *CADM2* tigRNA3 respectively (Fig. 2c-d). At certain sites such as WWOX tigRNA2, E140L outperformed E11R as the best mutant, exhibiting up to a 7.21-fold improvement over the wild-type ParTasR (Fig. 2e). Engineered ParTasR mutants did not outperform wild-type at every site, as exemplified by SDK1 tigRNA2 where E11R performed comparably to wild-type (Fig. 2f). Additionally, 9 endogenous sites exhibited virtually no editing (indel frequency <0.25%) for wild-type ParTasR with no rescue by engineered variants (Fig. S2). Additionally, four target sites contained single-nucleotide polymorphisms in the HEK293T cell line that likely impaired ParTasR recognition (Fig. S2). In contrast to its beneficial effects at *CXCR4* and *CA2* during the initial engineering campaign (Fig. 1g,h), D62L exhibited neutral or diminished activity compared to wild-type across the expanded loci (Fig. 2c–f). The D62L-containing triple mutant (E11R/D62L/E140L) also frequently underperformed relative to E11R alone pointing to context-dependent negative epistasis (Fig. 2c–f). Crucially, the beneficial E11R and E140L variants consistently matched or exceeded wild-type indel efficiencies across 29 qualifying sites spanning the 40-site multi-gene panel plus *CXCR4* and *CA2* (having excluded 4 sites with SNPs and 9 sites with mean wild-type indel frequency <0.25%).

To test whether removing the D62L mutation resolved this penalty, we next compared double-mutant combinations directly against triple-mutants (Fig. 2g-j). The E11R/E140L mutant consistently emerged as the best-performing mutant combination, outperforming wild-type ParTasR, E11R/D62L and both triple mutants (E11R/D62L/E140L and E11K/D62L/E140L). At the SDK1 tigRNA2 site, where individual substitutions had offered no improvement over wild-type (Fig. 2f), the E11R/E140L double mutant enhanced indel efficiency 1.36-fold, suggesting positive epistasis (Fig. 2g). Across additional endogenous targets, the E11R/E140L double mutant outperformed wild-type, achieving 1.85-fold, 1.32-fold, and 3.00-fold gains at *TTC7A* tigRNA2, *RBFOX1* tigRNA1, and *RBFOX1* tigRNA2, respectively (Fig. 2h–j). Finally, normalizing indel efficiencies across each transfection relative to internal wild-type editing across all qualifying targets confirmed that E11R/E140L produced the strongest overall enhancement with a mean 2.49-fold increase compared to wild-type (*P* < 0.0001; Fig. 2k). This translated to a mean 4.43 percentage-point gain in indel frequency compared to wild-type (reaching a mean indel frequency of 10.3%), significantly outperforming both the ERDLEL triple mutant (*P* < 0.0001) and the E11R single mutant (*P* < 0.001). We therefore designated E11R/E140L as the optimized engineered TasR (eTasR) for genome-editing applications. We also verified that eTasR is compatible with multiplexed delivery architectures. When co-transfected with a 10-guide tigRNA array (2- to 10-plex; Fig. 2l), eTasR retained robust editing activity at the *CA2* locus comparable to the triple-mutant ParTasR, confirming that the E11R/E140L substitutions do not compromise multi-guide array processing (Fig. 2m).

### Biochemical characterization reveals improvements in DNA cleavage kinetics and target engagement by engineered TasR variants

To investigate the biochemical basis underlying the improved performance of engineered ParTasR variants, we purified recombinant wild-type ParTasR, key engineered variants, and all corresponding catalytically dead ParTasR (dTasR) variants (Fig. 3a). We then systematically characterized their DNA cleavage kinetics and target-binding properties *in vitro*. To test whether engineered TasR variants also exhibit enhanced *in vitro* DNA cleavage, purified ParTasR proteins were assembled with a cognate tigRNA targeting a 653-bp double-stranded DNA (dsDNA) fragment of the EGFP gene, and cleavage products were monitored over a 30-minute time course (Fig. 3b and S2). Wild-type ParTasR exhibited progressive substrate cleavage, with cleavage products accumulating gradually throughout the reaction. Several engineered variants displayed markedly accelerated cleavage, with detectable cleavage products appearing earlier and approaching maximal substrate conversion within 10 minutes. Quantification of the fraction of DNA cleaved over time revealed that E11R, E140L, and E11R/E140L (eTasR) exhibited substantially faster cleavage kinetics than wild-type ParTasR, whereas D62L produced a slight improvement (Fig. 3c and S5). E140L and eTasR achieved approximately 80% substrate cleavage in 5 minutes, whereas wild-type ParTasR required 30 minutes to reach equivalent substrate cleavage. These results indicate that engineered TasR variants have enhanced overall cleavage activity, providing a biochemical basis for their increased intracellular indel efficiency.

**Figure 3.**
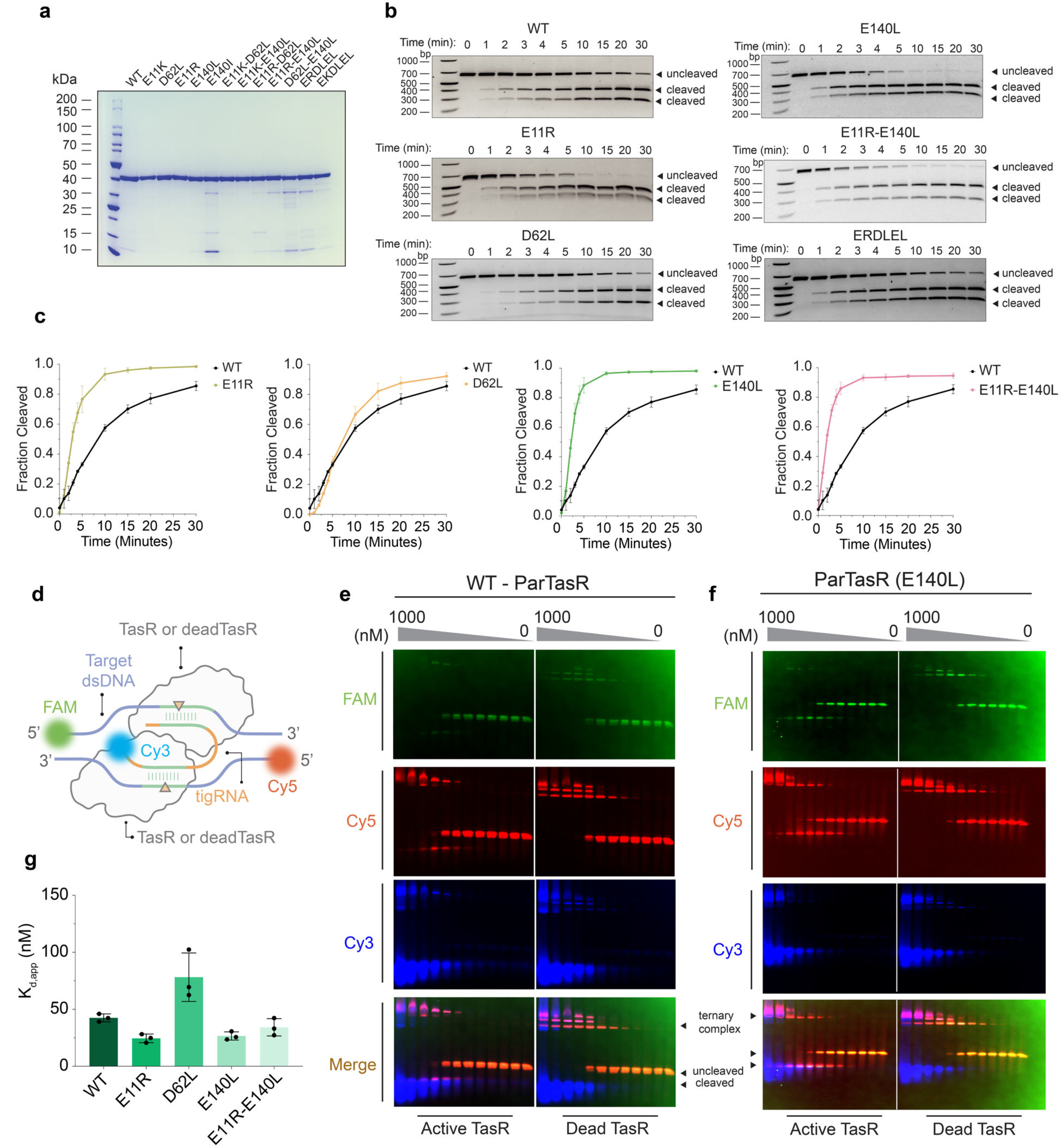
Biochemical characterization of engineered TasR variants reveals enhanced DNA cleavage kinetics and target-binding affinity. (**a**) SDS–PAGE analysis of purified recombinant wild-type (WT) ParTasR and engineered variants, including E11K, D62L, E11R, E140I, E140L, and combinatorial mutants. Proteins were resolved by SDS–PAGE and visualized by Coomassie staining. A prominent band at approximately 40 kDa corresponds to the expected molecular weight of ParTasR, confirming successful recombinant expression and purification of the tested variants. (**b**) Representative time-course DNA cleavage assays comparing WT ParTasR with E11R, D62L, E140L, E11R/E140L, and E11R/D62L/E140L (ERDLEL). Purified TasR proteins were assembled with cognate tigRNA and incubated with target double-stranded DNA (dsDNA). Reactions were sampled at the indicated time points (0–30 min), and cleavage products were resolved by agarose gel electrophoresis. Arrowheads indicate uncleaved DNA substrate and the resulting cleavage products. Engineered variants, particularly E11R, E140L, and E11R/E140L, exhibited accelerated accumulation of cleavage products relative to WT TasR. (**c**) Quantification of DNA cleavage kinetics for E11R, D62L, E140L, and E11R/E140L compared with WT ParTasR. The fraction of DNA cleaved was calculated from the relative abundance of cleaved and uncleaved substrates at each time point. Engineered variants exhibited distinct improvements in cleavage kinetics, with E140L and E11R/E140L reaching near-maximal substrate conversion substantially faster than WT TasR. D62L displayed a comparatively modest kinetic improvement. Curves illustrate the time-dependent accumulation of cleaved DNA, highlighting differences in reaction rates rather than necessarily increased endpoint cleavage efficiency. (**d**) Schematic of the multicolor electrophoretic mobility shift assay (EMSA) used to characterize TasR–tigRNA–DNA complex formation and target engagement. The assay incorporated a Cy3-labeled tigRNA and a target dsDNA substrate labeled with FAM and Cy5 at opposite ends. Catalytically active TasR or nuclease-inactive TasR (dTasR) was assembled with tigRNA and incubated with fluorescently labeled target dsDNA. The three fluorophores enabled visualization of guide RNA, DNA substrate, cleavage products, and higher-molecular-weight ribonucleoprotein complexes. (**e**) Representative multicolor EMSA analysis of WT ParTasR and its dTasR counterpart across a protein concentration gradient (0–1,000 nM). Fluorescence images show FAM-labeled DNA (green), Cy5-labeled DNA (red), Cy3-labeled tigRNA (blue), and merged fluorescence channels. Increasing protein concentrations resulted in the appearance of slower-migrating species containing both tigRNA and target DNA signals, consistent with the formation of ternary TasR–tigRNA–DNA complexes. Catalytically active TasR additionally generated DNA cleavage products, whereas dTasR retained the uncleaved DNA substrate while forming target-bound complexes. Arrowheads indicate ternary complexes, uncleaved DNA, and cleaved DNA products. (**f**) Representative multicolor EMSA analysis of the engineered E140L variant and its catalytically inactive counterpart across the same protein concentration gradient (0–1,000 nM). Fluorescence channels and annotations are as described in e. E140L retained the ability to form higher-molecular-weight complexes containing tigRNA and target dsDNA, while displaying altered distributions of shifted species and cleavage products relative to WT ParTasR, consistent with differences in target engagement and catalytic behavior. (**g**) Quantification of apparent DNA-binding affinities of WT ParTasR and engineered variants determined from concentration-dependent EMSA measurements. Apparent dissociation constants (Kd,app) were approximately 42 nM for WT, 24 nM for E11R, 77 nM for D62L, 27 nM for E140L, and 34 nM for E11R/E140L. Lower K_d,app values indicate stronger apparent target binding under the assay conditions. E11R exhibited the strongest apparent DNA-binding affinity, whereas D62L showed reduced apparent affinity relative to WT. Individual data points represent independent replicates; bars indicate mean values, and error bars indicate ±SD.

To further investigate the underlying mechanism driving this accelerated cleavage— specifically whether it stems from enhanced target DNA binding or increased intrinsic catalytic activity—we performed a multi-label electrophoretic mobility shift assay (EMSA). The Cy3-labeled tigRNA was used to track the position of the RNP complex, while target dsDNA substrate possessed 5’-FAM and 5’-Cy5 fluorophores on the top and bottom strands respectively (Fig. 3d). Because cleavage of the DNA target could affect RNP residence, active and dTasR variants were run simultaneously across a series of RNP concentrations against a constant target DNA concentration.

For wild-type ParTasR, increasing protein concentrations produced distinct mobility-shifted species containing both tigRNA and target DNA fluorescence signals, consistent with the formation of an RNP–DNA complex (Fig. 3e and S6). Notably, RNP-DNA binding resolved into multiple discrete shifted species rather than a single band representing the ternary TasR–tigRNA–DNA complex. The lowest co-migrating band represents a minimal RNP–target DNA complex, whereas the upshifted species suggest the concentration-dependent assembly of higher-order complexes, such as two TasR RNPs occupying individual spacers on the same DNA target. Short DNA fragments consistent with target cleavage were observed in reactions containing catalytically active TasR but were absent in reactions containing dTasR. Analyses of the E140L mutant revealed similar trends but yielded more cleaved DNA fragments than WT, with the ternary complex becoming visible at lower concentrations of RNP (Fig. 3f). These observations indicate that engineered TasR variants retain the capacity to assemble target-bound ribonucleoprotein complexes while exhibiting altered biochemical behavior.

To quantitatively compare target engagement among engineered variants in our EMSA assays, we determined apparent dissociation constants (Kd,app) across dTasR RNP titrations (Fig. 3g). Wild-type dTasR exhibited a Kd,app of ∼42 nM, whereas mutants E11R and E140L displayed stronger binding with Kd,app of ∼24 nM and ∼27 nM respectively. Stacking the mutations in E11R/E140L also exhibited improved Kd,app compared to wild-type of ∼34 nM, though the combined effect was non-additive and slightly weaker than either single mutant alone. In contrast, D62L showed substantially weaker apparent binding, with a Kd,app of ∼77 nM. Thus, E11R exhibited the strongest apparent DNA-binding affinity among the tested variants, while E140L combined improved apparent binding with markedly accelerated DNA cleavage. The observed improvements in apparent DNA-binding affinity do not directly parallel enhancements in DNA cleavage kinetics. Although E11R exhibited the strongest apparent target binding, E140L and eTasR displayed particularly rapid cleavage kinetics, indicating that enhanced DNA engagement alone does not fully explain catalytic performance. The biochemical behavior of D62L further illustrates the distinction between target engagement and cleavage efficiency. Despite exhibiting weaker apparent DNA binding than wild-type ParTasR, D62L retained cleavage activity comparable to wild-type *in vitro*, suggesting that enhanced post-binding catalytic efficiency can offset reduced target affinity under purified assay conditions. This trade-off helps reconcile D62L’s biochemical profile with its cellular performance: while weakened binding affinity likely limits editing across most endogenous loci, compensatory post-binding efficiency enables robust activity at favorable targets such as *CXCR4* and *CA2*. These findings underscore the importance of evaluating engineered nucleases using complementary biochemical and cellular assays rather than relying on either measurement alone.

### High-throughput engineered TasR screening uncovers sequence preferences and target-dependent editing outcomes

During our initial characterization of engineered TasR variants, we observed substantial differences in indel efficiency even among target sites located in close genomic proximity (Fig. 2c–k). These observations suggested that local sequence context may contribute to differences in indel outcomes, although contributions from local chromatin accessibility and DNA repair cannot be excluded. The relative contributions of these factors remain unresolved. To further characterize the observed variability in eTasR-mediated editing, we subsequently conducted a high-throughput screen in mammalian cells. The unusual bipartite organization of the TIGR–TasR targeting system raised the possibility that individual nucleotide identities and interactions between different regions of the target sequence could influence productive target recognition and cleavage. To investigate these relationships at scale, we established a pooled screen comprising 11,998 self-targeting tigRNA–DNA target pairs, enabling quantitative analysis of sequence-dependent indel outcomes mediated specifically by our eTasR variant.

We designed a self-targeting lentiviral library in which each construct encoded a tigRNA alongside its cognate DNA target site (Fig. 4a)^33^. Specifically, each vector expressed a tigRNA from a mouse U6 promoter upstream of a unique construct barcode and an 18-nucleotide target sequence complementary to the two programmed spacer segments of the guide. By physically linking the tigRNA and its cognate DNA target within the same construct, our design enabled the activity of individual tigRNAs to be evaluated in a pooled format while preserving the correspondence between guide identity and indel outcome. The resulting library comprised 11,998 unique tigRNA–target pairs, approximately half of which contained synthetic target sequences and half contained sequences derived from intronic regions of the human genome. Intronic rather than coding sequences were selected to minimize the potential disruption of essential gene function. This library composition incorporated both synthetic and naturally occurring genomic sequences, providing a diverse sequence space for investigating the determinants of eTasR-mediated DNA cleavage (Fig. S7).

**Figure 4.**
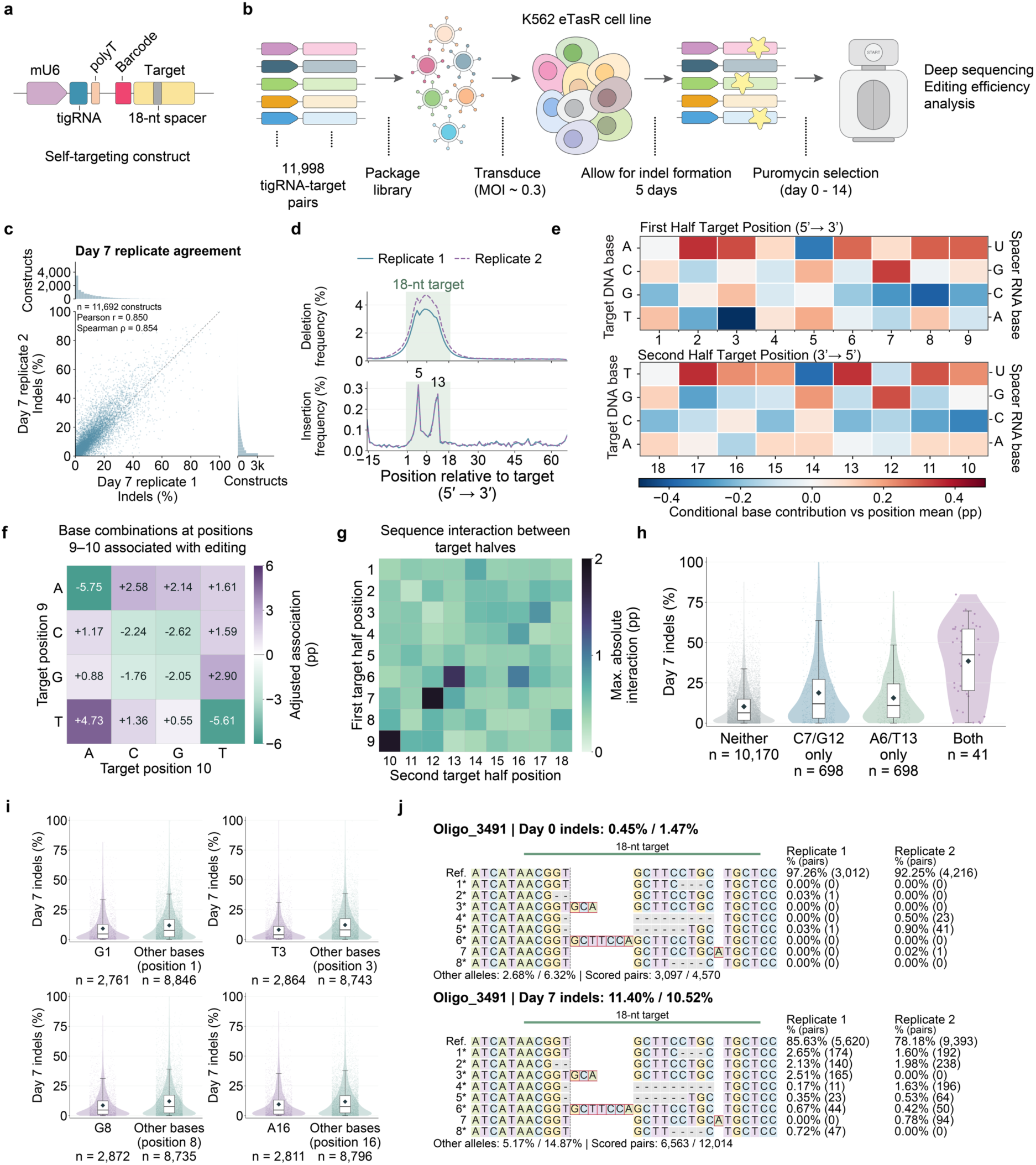
High-throughput eTasR screening reveals sequence determinants and target-dependent editing outcomes of engineered TasR. (**a**) Schematic of the self-targeting lentiviral library construct used for high-throughput eTasR screening. Each construct contains a mouse U6 (mU6) promoter-driven tigRNA expression cassette followed by a poly(T) transcription termination sequence, a 12-nucleotide barcode, and its corresponding DNA target containing an 18-nucleotide target region. The linked tigRNA–target architecture enables simultaneous expression of the guide RNA and quantification of editing outcomes at its cognate target sequence within a pooled library. (**b**) Schematic of the pooled screening workflow. A library comprising 11,998 distinct tigRNA–target pairs was packaged into lentiviral particles and transduced into K562 cells stably expressing the engineered E11R/E140L TasR variant at a multiplicity of infection (MOI) of approximately 0.3. Following transduction, cells were maintained for five days to permit genome editing and subjected to puromycin selection during the indicated screening period (days 0–14). Integrated target sequences were subsequently amplified from genomic DNA and analyzed by deep sequencing to quantify insertion and deletion (indel) frequencies across the library. (**c**) Reproducibility of the pooled TasR screen across two biological replicates at day 7. Scatter plot comparing indel frequencies for individual tigRNA–target constructs between replicates, with marginal histograms showing the corresponding distributions of indel efficiencies. Each point represents an individual construct. Replicate measurements exhibited strong positive agreement (Pearson *r* = 0.850; Spearman’s ρ = 0.854), demonstrating reproducible detection of sequence-dependent differences in indel efficiency across the screened library. (**d**) Positional distributions of deletions (top) and insertions (bottom) generated by E11R/E140L-mediated DNA cleavage, plotted relative to the 18-nucleotide target region (shaded green). Solid and dashed lines represent biological replicates 1 and 2, respectively. Deletions were distributed across the target region, whereas insertions exhibited distinct positional peaks. The similar profiles between replicates indicate reproducible, nonrandom patterns of indel formation. (**e**) Position-specific nucleotide contributions to E11R/E140L-mediated indel efficiency. Heatmaps show the conditional contribution of each nucleotide relative to the positional mean, expressed in percentage points (pp). To highlight symmetry across the 18-nucleotide target, the first half (positions 1–9, ordered 5′ → 3′) is shown in the upper panel and the second half (positions 18–10, ordered 3′ → 5′) is shown in the lower panel. Left y-axes indicate the target DNA base, and right y-axes indicate the corresponding spacer RNA base (U, G, C, and A). Positive (red) and negative (blue) values indicate nucleotide identities associated with increased or decreased indel efficiency relative to the positional mean, respectively. (**f**) Heatmap of sequence interactions between the two halves of the 18-nucleotide target. Positions 1–9 of the first target half are plotted against positions 10–18 of the second target half. Color intensity represents the maximum absolute interaction contribution, expressed in percentage points, with darker colors indicating stronger model-derived interactions. The nonuniform interaction landscape identifies position pairs whose sequence features are associated with indel efficiency, suggesting that nucleotide contributions from the two target halves are not entirely independent. (**g**) Heatmap showing associations between dinucleotide combinations at target positions 9 and 10 and indel efficiency. Rows indicate the nucleotide identity at position 9, and columns indicate the nucleotide identity at position 10. Values represent adjusted associations with indel efficiency in percentage points, with purple indicating positive associations and green indicating negative associations. The T9/A10 combination exhibited a positive association (+4.73 pp), whereas A9/A10 (−5.75 pp) and T9/T10 (−5.61 pp) exhibited strong negative associations, highlighting the importance of central target sequence context. (**h**) Association between selected target sequence features and indel efficiency. Violin plots show the distributions of day 7 indel frequencies for constructs containing neither C7/G12 nor A6/T13 (n = 10,170), C7/G12 only (n = 698), A6/T13 only (n = 698), or both sequence features (n = 41). Constructs containing both features exhibited a higher distribution of indel efficiencies than the other groups, suggesting that combinations of favorable nucleotide identities may be associated with enhanced TasR-mediated cleavage. Individual construct measurements are overlaid, with internal box plots summarizing the distributions. (**i**) Associations between individual nucleotide identities and day 7 indel efficiency at selected target positions. Violin plots compare constructs containing G at position 1 (G1), T at position 3 (T3), G at position 8 (G8), or A at position 16 (A16) with constructs containing the alternative nucleotide identities at each respective position. Sample sizes are indicated beneath each group. Individual measurements and internal box plots illustrate the distributions of indel frequencies, revealing heterogeneous effects of individual nucleotide identities on E11R/E140L-mediated editing. (**j**) Representative amplicon sequencing profiles of a self-targeting library construct (Oligo_3491) at day 0 (top) and day 7 (bottom). Sequencing alignments illustrate the reference target sequence and representative edited alleles containing insertions or deletions within or near the 18-nucleotide target region (green bar). The percentage and number of reads corresponding to each allele are shown for two biological replicates. Total indel frequencies increased from 0.45% and 1.47% at day 0 to 11.40% and 10.52% at day 7 for replicates 1 and 2, respectively, demonstrating the accumulation of E11R/E140L-mediated editing outcomes over the screening period.

To perform the screen, we established a K562 cell line stably expressing the eTasR variant and transduced the pooled self-targeting library at day −5 at a multiplicity of infection (MOI) of approximately 0.3 (Fig. 4b). Following transduction, cells were maintained for five days to permit eTasR-mediated editing of the integrated target sequences. Puromycin selection was then initiated at day 0 and maintained through day 14 to enrich cells carrying the lentiviral library. Genomic DNA was collected at days 0 and 7, and the integrated tigRNA–target regions were amplified and subjected to high-throughput sequencing to quantify indel outcomes.

We first evaluated the reproducibility of the pooled screening platform by comparing indel efficiencies between biological replicates. Analysis of day 7 indel frequencies revealed a positive correlation between replicate measurements across the library, with a Pearson correlation coefficient of approximately 0.85 (Fig. 4c). Although indel efficiencies for individual tigRNAs varied between replicates, the overall correlation indicated good reproducibility across the screen. The distribution of indel frequencies was highly heterogeneous, with many constructs exhibiting relatively low indel frequencies and a smaller subset supporting substantially higher indel efficiencies. This broad distribution suggests that target sequence is an important determinant of eTasR activity and provides a quantitative basis for identifying sequence features associated with efficient DNA cleavage.

To characterize the mutational outcomes generated by eTasR, we next examined the positional distributions of deletions and insertions relative to the programmed 18-nucleotide target sequence (Fig. 4d). Deletion events were broadly distributed across the target sequence, whereas insertion frequencies exhibited distinct positional peaks, potentially reflecting the characteristic cleavage pattern of ParTasR at positions 5 and 13 within the target sequence. These positional patterns were reproducible across replicates, consistent with previous studies demonstrating that the repair of nuclease-induced DNA double-strand breaks generates heterogeneous yet nonrandom mutational outcomes^34–37^. The distinct spatial distributions of insertions and deletions characterize the mutational spectrum associated with eTasR-mediated genome editing.

We next investigated whether individual nucleotide identities within the 18-nucleotide target sequence contributed to indel frequencies. To this end, we analyzed the relationship between target-base identity at each position and the observed indel frequency using a sequence-based predictive model. This analysis revealed position-dependent single-nucleotide contributions across the 18-nucleotide target, measured in percentage points (pp) of indel frequency, with positive contributions led by T17 (+0.36 pp), A2 (+0.35), T13 (+0.35), C7 (+0.33), A3 (+0.32), and G12 (+0.31) and negative contributions led by T3 (−0.48 pp), G8 (−0.40), T14 (−0.37), A5 (−0.34), and C10 (−0.32) (Fig. 4e). Aligning the first target half (positions 1–9, 5′→3′) with the reverse complement of the second target half (positions 18–10, 3′→5′), which places corresponding tigRNA spacer nucleotides in the same register, revealed conserved base preferences at equivalent positions across both halves (Pearson *r* = 0.844, exact column permutation *P* < 0.0001). Consistent with the symmetric organization of the TasR–tigRNA complex, sequence preferences observed at a given register in one spacer half are mirrored at the corresponding position in the second half, indicating that both halves experience shared structural constraints governing eTasR activity.

Beyond these single-nucleotide effects, we next investigated whether the interactions between the two halves of the target sequence contributed to indel frequency. We therefore quantified pairwise sequence interactions between positions 1–9 and positions 10–18, accounting for additive single-nucleotide contributions (Fig. 4f and S5). This analysis revealed a nonuniform interaction landscape, with specific position pairs exhibiting stronger associations with indel efficiency than others. Particularly prominent interactions were observed at the central junction of the target—led by positions 9–10, 7–12 and 6–13. Consistent with structural and biochemical studies demonstrating that TasR forms a C2-symmetric homodimer in which both tigRNA spacers must act in tandem to license double-strand cleavage^23^, these findings indicate that the two target halves do not contribute independently to eTasR activity. Rather, sequence context across the central boundary appears to coordinate productive target engagement or assembly of a cleavage-competent complex, although targeted biochemical and structural studies will be needed to determine whether these statistical dependencies arise from direct molecular contacts.

Among all cross-half pairs examined, the interaction between nucleotides 9 and 10 exhibited the strongest association with indel efficiency. Analysis of the 16 possible dinucleotide combinations at these positions revealed a distinct sequence-dependent pattern in indel frequency (Fig. 4g). Specifically, all four homotypic dinucleotides consisting of identical bases at positions 9 and 10 were strongly associated with reduced editing, with A9/A10 (−5.75 pp) and T9/T10 (−5.61 pp) exhibiting the largest negative effects in the matrix, alongside C9/C10 (−2.24 pp) and G9/G10 (−2.05 pp). Outside the homotypic diagonal, only the heterotypic C/G combinations C9/G10 (−2.62 pp) and G9/C10 (−1.76 pp) showed negative associations, whereas all 10 remaining heterotypic pairs yielded positive contributions (+0.55 to +4.73 pp), led by T9/A10 (+4.73 pp).

To examine how these model-derived features translate into raw indel outcomes, we stratified target sequences according to the presence of specific nucleotide identities and cross-half combinations at defined positions. At the previously identified 7–12 and 6–13 interaction sites, the presence of either C7/G12 or A6/T13 alone increased day 7 indel frequencies over targets lacking both features and combining both motifs further elevated indel frequency (Fig. 4h). Although the dual-motif group comprised far fewer constructs (n = 41), its pronounced upward shift indicates that substantially higher indel frequency can be achieved through rational target-site selection. In contrast to these combinatorial sequence motifs, individual nucleotide identities at positions 1, 3, 8, and 16 exhibited more modest and heterogeneous associations with indel efficiency (Fig. 4i). Together, these analyses indicate that eTasR-mediated cleavage is shaped by combinatorial sequence interactions across the central target region rather than solely by independent additive preferences at individual nucleotide positions.

Finally, to illustrate the indel outcomes identified through pooled sequencing, we examined representative amplicon sequences from an individual library construct (Fig. 4j). Comparison of sequencing reads collected at day 0 and day 7 revealed a substantial increase in the frequency of insertion and deletion events within the programmed target region. For the representative construct, indel frequencies increased from approximately 0.45% and 1.47% at day 0 to 11.40% and 10.52% at day 7 in the two biological replicates, respectively. The edited reads contained a heterogeneous collection of deletion and insertion alleles, consistent with eTasR-mediated DNA cleavage followed by cellular DNA repair. The similarity in overall indel frequencies between replicates further supports the reproducibility of the pooled screening measurements.

These results establish a high-throughput framework for quantitatively profiling the sequence-dependent genome-editing activity of eTasR in mammalian cells. Analysis of 11,998 tigRNA–target pairs revealed substantial heterogeneity in indel efficiency, reproducible positional patterns of insertion and deletion events, and distinct sequence features associated with enhanced or reduced activity. Notably, active editing was observed across all four nucleotide identities at every position of the 18-nucleotide target, confirming that eTasR functions as a genuinely PAM-independent nuclease capable of targeting virtually any sequence context, even as local sequence features modulate absolute cleavage efficiency. These findings extend our biochemical characterization by demonstrating that, beyond the intrinsic catalytic properties of the engineered nuclease, target sequence context represents an important determinant of editing performance. The resulting dataset provides a foundation for developing sequence-informed tigRNA design strategies and further improving the efficiency and predictability of engineered TIGR–TasR-mediated genome editing.

### Engineered TasR enhances programmable transcriptional repression

Having established that protein engineering could improve the DNA-targeting properties of ParTasR, we next investigated whether these enhancements could be translated into efficient transcriptional repression. To this end, we developed an engineered TIGR interference (eTIGRi) platform by fusing catalytically inactive eTasR variants to the Krüppel-associated box (KRAB) transcriptional repression domain from human ZIM3^38^. To investigate whether the spatial arrangement of the repressor domain influenced transcriptional silencing, we constructed two fusion architectures in which ZIM3-KRAB was positioned at either the N or C terminus of dParTasR (Fig. 5a). Both configurations incorporated nuclear localization signals. We additionally employed tigRNA arrays to direct the eTIGRi complexes to multiple genomic positions surrounding the transcription start site (TSS), enabling recruitment of transcriptional repressors to promoter-proximal regions (Fig. 5a,b).

**Figure 5.**
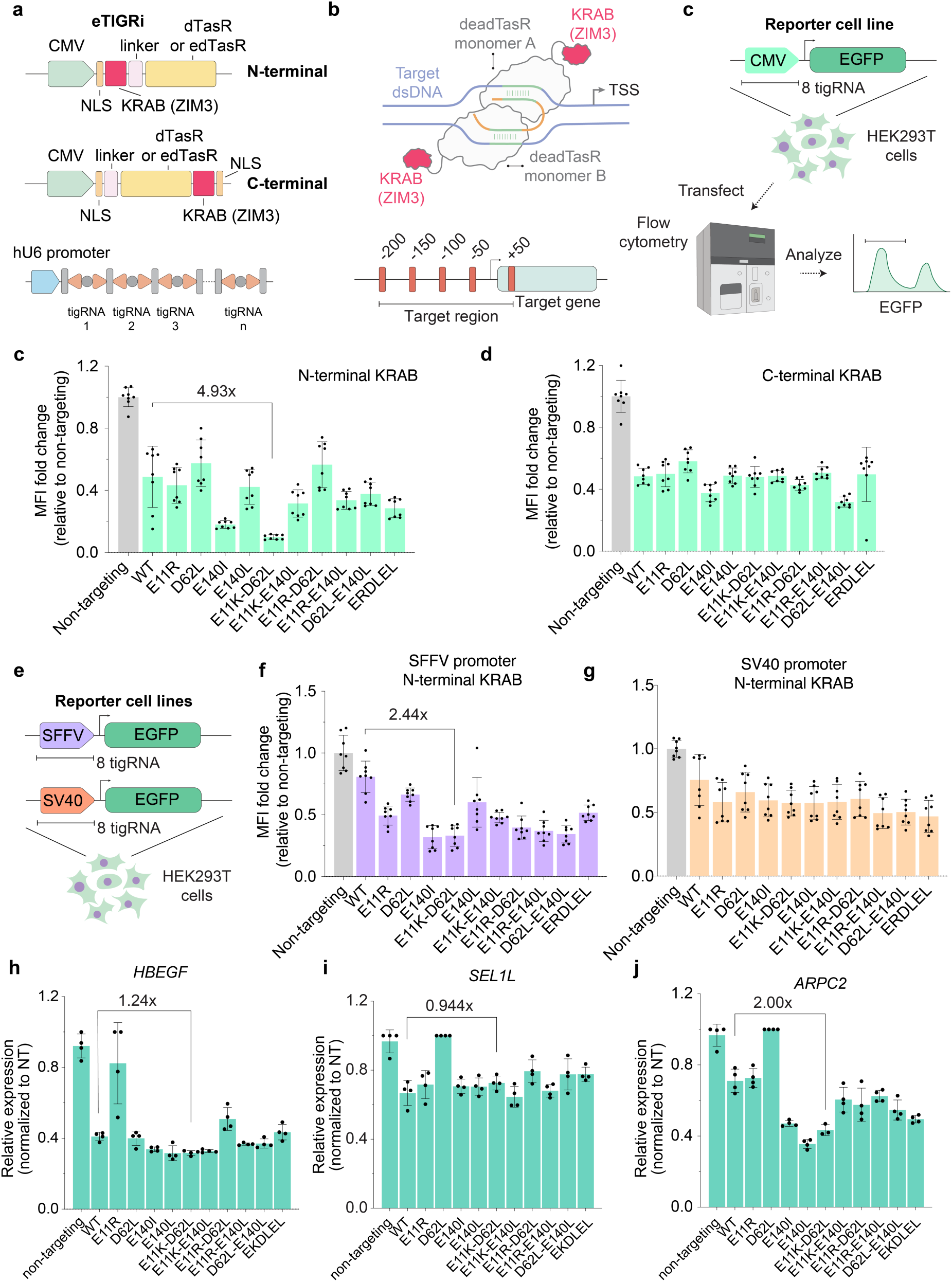
Engineering TasR for transcriptional interference identifies E11K/D62L as an optimal variant distinct from the genome-editing nuclease. (**a**) Schematic representation of the engineered TIGR interference (eTIGRi) platform. Catalytically inactive wild-type or engineered TasR (dTasR) was fused to the KRAB (ZIM3) transcriptional repression domain at either the N terminus (top) or C terminus (middle), with nuclear localization signals (NLS) and flexible linkers. A multiplexed tigRNA array expressed from a human U6 (hU6) promoter enabled simultaneous recruitment of eTIGRi complexes to multiple genomic target sites (bottom). (**b**) Schematic of programmable transcriptional repression mediated by the eTIGRi platform. The dTasR homodimer, directed by tigRNA, recognizes target double-stranded DNA (dsDNA) and recruits KRAB (ZIM3) repression domains to regulatory regions surrounding the transcription start site (TSS). Multiple tigRNAs were designed to target positions upstream and downstream of the TSS to facilitate transcriptional interference through localized recruitment of transcriptional repression machinery. (**c**) Schematic of the EGFP reporter assay used to evaluate eTIGRi activity. HEK293T cells harboring a CMV promoter-driven EGFP reporter were transfected with eTIGRi expression constructs and an array of eight tigRNAs targeting the reporter regulatory region. EGFP fluorescence was quantified by flow cytometry to assess transcriptional repression. (**d-e**) Comparison of transcriptional repression mediated by wild-type and engineered dTasR variants fused to KRAB (ZIM3) at the N terminus (**d**) or C terminus (**e**). EGFP median fluorescence intensity (MFI) was normalized to the non-targeting control, with lower values indicating stronger repression. N-terminal KRAB fusion exhibited a broader range of repression efficiencies among engineered variants, with E11K/D62L producing the strongest reduction in EGFP fluorescence, corresponding to a 4.93-fold improvement in repression relative to wild-type dTasR. In contrast, C-terminal KRAB fusions exhibited less pronounced differences among variants, highlighting the influence of effector-domain orientation on eTIGRi performance. (**f**) Schematic of additional EGFP reporter cell lines used to evaluate the effects of promoter context on eTIGRi activity. EGFP expression was driven by either the spleen focus-forming virus (SFFV) promoter or the simian virus 40 (SV40) promoter. Each reporter was targeted using an array of eight tigRNAs, and transcriptional repression was quantified by flow cytometry. (**g-h**) Evaluation of N-terminal KRAB-fused eTIGRi variants in HEK293T reporter cells expressing EGFP from the SFFV (**g**) or SV40 (**h**) promoter. EGFP MFI was normalized to the corresponding non-targeting control. Engineered variants exhibited promoter-dependent differences in repression efficiency, with several combinations outperforming wild-type dTasR. These results indicate that eTIGRi activity is influenced by both the engineered TasR background and the regulatory architecture of the target promoter. (**i-j**) Evaluation of eTIGRi-mediated transcriptional repression at endogenous *HBEGF* (**i**), *SEL1L* (**j**) and *ARPC2* (**k**) loci. Transcriptional knockdown was quantified relative to the corresponding non-targeting control. Individual data points represent independent replicates; bars indicate mean values, and error bars indicate ±SD.

We first evaluated the transcriptional repression activity of engineered TasR variants using a HEK293T reporter cell line constitutively expressing EGFP under the control of a CMV promoter. Eight tigRNAs were designed to target the promoter region, and repression efficiency was quantified by flow cytometry as the change in EGFP median fluorescence intensity (MFI) relative to a non-targeting control. Both N- and C-terminal KRAB fusion architectures mediated substantial repression of EGFP expression, with wild-type dTasR reducing fluorescence to approximately 50% of the non-targeting control (Fig. 5c,d). However, the relative performance of engineered variants differed markedly between the two configurations. In the N-terminal KRAB architecture, several substitutions enhanced repression beyond the wild-type construct, with the E11K/D62L double mutant exhibiting the strongest activity and reducing EGFP fluorescence to approximately 10% of the non-targeting control. This corresponds to an approximately fivefold reduction in residual EGFP fluorescence relative to wild-type TIGRi. E140I also improved repression, reducing EGFP fluorescence to approximately 20% of the non-targeting control. By contrast, the C-terminal KRAB architecture exhibited a narrower range of repression efficiencies, with most engineered variants producing residual fluorescence levels between approximately 30% and 60% of the non-targeting control. These findings indicate that the positioning of the KRAB domain strongly influences the functional consequences of TasR engineering; accordingly, we selected the N-terminal configuration for subsequent TIGRi experiments.

To determine whether the enhanced repression observed in the CMV reporter system was maintained across distinct promoter contexts, we next evaluated TIGRi activity in two additional HEK293T reporter cell lines expressing EGFP under the control of the spleen focus-forming virus (SFFV) or simian virus 40 (SV40) promoters (Fig. 5e). Using the N-terminal KRAB architecture, we compared the repression efficiencies of wild-type and engineered TasR variants across both reporter systems. In the SFFV reporter, wild-type TIGRi produced a modest reduction in EGFP fluorescence, whereas several engineered variants exhibited substantially greater repression. Notably, E11R, E140I, and E11K/D62L reduced residual EGFP fluorescence to approximately 30–40% of the non-targeting control, compared with approximately 80% for wild-type TIGRi (Fig. 5f). These results indicate that TasR engineering can enhance transcriptional repression even in promoter contexts where the wild-type system exhibits relatively limited activity. In contrast, engineered variants displayed more modest performance at the SV40 reporter, reducing EGFP fluorescence to approximately 40–65% of the non-targeting control, compared with approximately 75% for wild-type TIGRi (Fig. 5g). Together, these findings demonstrate that the magnitude of repression enhancement is influenced by promoter architecture, although engineered TasR variants generally maintained or improved activity relative to the wild-type system, mirroring the target-dependent variability observed in genome editing.

We next investigated whether the improvements observed in synthetic reporter systems could be extended to endogenous genomic loci. We targeted three endogenous genes, *HBEGF*, *SEL1L*, and *ARPC2*, and quantified transcriptional repression by RT–qPCR, expressed as the fraction of transcript abundance remaining relative to a non-targeting control (Fig. 5h–j). At the *HBEGF* locus, wild-type TIGRi reduced relative transcript expression to approximately 0.40, whereas several engineered variants exhibited lower residual expression (Fig. 5h). At *SEL1L*, wild-type TIGRi reduced relative expression to approximately 0.65, with most engineered variants exhibiting comparable or weaker repression (Fig. 5i). At *ARPC2*, wild-type TIGRi reduced relative expression to approximately 0.70, whereas several engineered variants exhibited stronger transcriptional repression (Fig. 5j). Although the magnitude of repression and the relative performance of individual variants differed across the three endogenous loci, these observations were consistent with the context-dependent activity observed in the reporter assays. Collectively, the reporter and endogenous gene expression measurements demonstrated that engineering TasR can enhance transcriptional repression, although the magnitude of improvement depended on the targeted promoter and the spatial arrangement of the KRAB repression domain. Notably, D62L-containing mutants drove robust transcriptional knockdown despite exhibiting weaker DNA binding in our EMSA assays (Fig. 3g). Consistent with this decoupling, the optimal nuclease variant (eTasR; E11R/E140L) was not the best-performing variant for transcriptional repression, indicating that mutations maximizing DNA cleavage do not directly translate to catalytically inactive effector fusions. While stronger DNA binding would in principle favor transcriptional regulation, the pronounced performance gap between N- and C-terminal KRAB fusions suggests that the spatial positioning and orientation of the effector complex further govern repression efficiency. Based on overall performance across the reporter systems and endogenous targets, we selected E11K/D62L as the best-performing TIGRi variant, hereafter referred to as eTIGRi. These findings reinforce the importance of evaluating engineered ParTasR variants across distinct effector architectures and genomic contexts.

### Engineering TasR enhances programmable transcriptional activation across endogenous genomic loci

To investigate whether protein engineering could further improve TIGR–TasR-mediated transcriptional regulation, we adapted the previously reported TIGRa-Ultra platform by incorporating engineered TasR variants^24^. TIGRa-Ultra utilizes catalytically inactive TasR (dTasR) fused to NFZ and p65 transcriptional activation modules, together with nuclear localization signals, to enable programmable activation of endogenous genes. As tigRNA arrays are readily processed inside the cell, the platform additionally employs tigRNA arrays to recruit transcriptional activators to multiple genomic positions upstream of the transcription start site (TSS), facilitating transcriptional activation at multiple target promoters (Fig. 6a,b). Building upon this established architecture, we substituted the wild-type dTasR component with engineered variants carrying E11R, D62L, and E140L substitutions, individually or in combination, while retaining the original transcriptional activation modules and multiplexed tigRNA configuration. We then systematically evaluated whether these substitutions could improve transcriptional activation across a panel of endogenous genomic loci.

**Figure 6.**
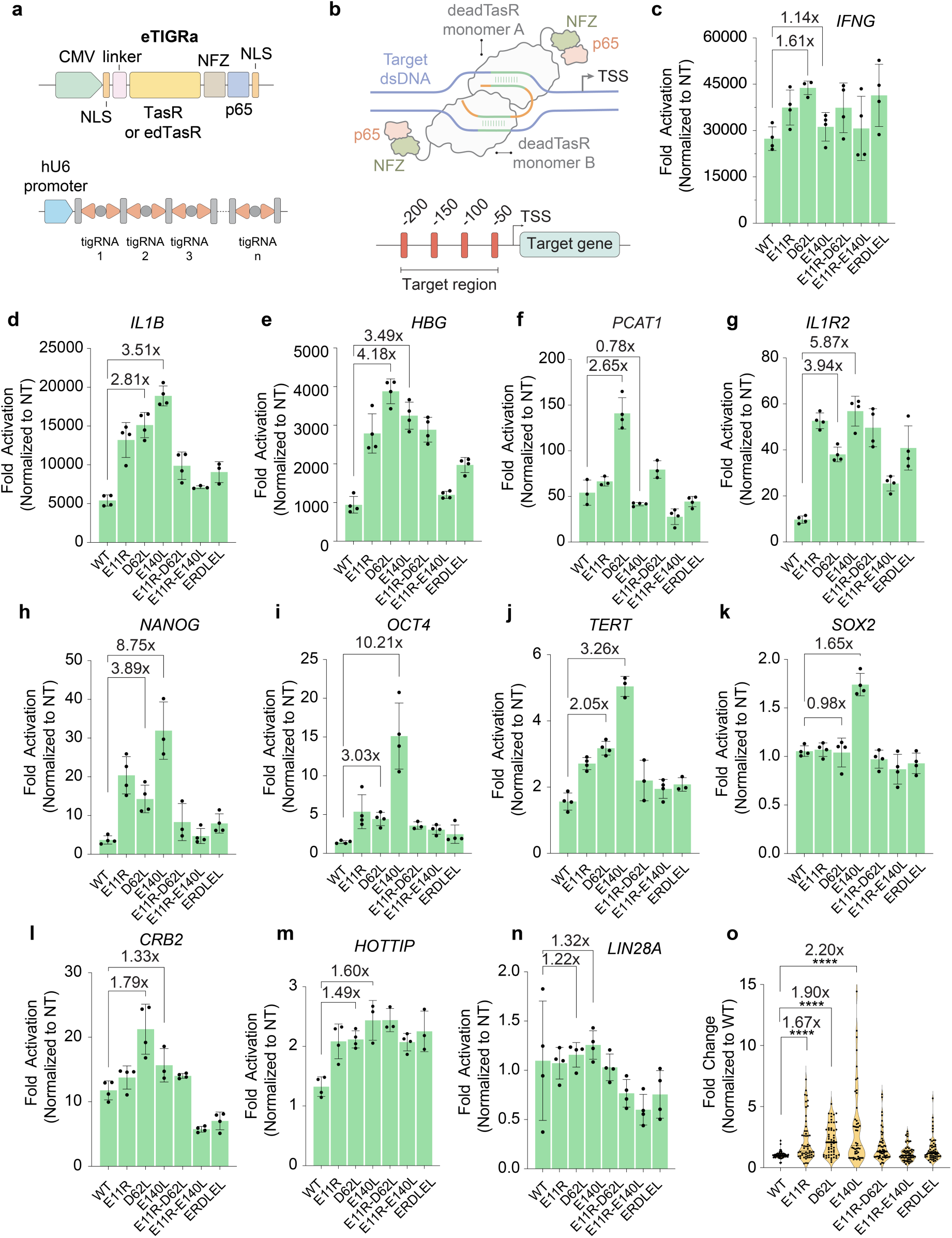
Engineering TasR for transcriptional activation identifies E140L as a broadly effective variant distinct from those optimized for genome editing and transcriptional interference. (**a**) Schematic of the engineered TIGR activation (eTIGRa) platform, adapted from the previously reported TIGRa-Ultra architecture. Catalytically inactive wild-type or engineered TasR (dTasR) was fused to NFZ and p65 transcriptional activation modules, together with nuclear localization signals (NLS), to enable programmable activation of endogenous genes. A multiplexed tigRNA expression array driven by a human U6 (hU6) promoter was used to recruit eTIGRa complexes to multiple genomic target sites. (**b**) Schematic of eTIGRa-mediated transcriptional activation. The dTasR homodimer, directed by tigRNA, recognizes target double-stranded DNA (dsDNA) and recruits NFZ and p65 activation modules to regulatory regions proximal to the transcription start site (TSS). Multiple tigRNAs were designed to target positions upstream of the TSS, facilitating localized recruitment of transcriptional activation machinery. (**c–n**) Comparison of transcriptional activation mediated by wild-type (WT) and engineered dTasR variants at 12 endogenous genomic loci: *IFNG* (c), *IL1B* (d), *HBG* (e), *PCAT1* (f), *IL1R2* (g), *NANOG* (h), *OCT4* (i), *TERT* (j), *SOX2* (k), *CRB2* (l), *HOTTIP* (m) and *LIN28A* (n). Gene expression was quantified by RT–qPCR and normalized to the corresponding non-targeting (NT) tigRNA control. Fold activation is shown for WT dTasR and the E11R, D62L, E140L, E11R/D62L, E11R/E140L and E11R/D62L/E140L variants. E140L exhibited the strongest or among the strongest transcriptional activation activities across multiple endogenous targets, with particularly pronounced improvements at *IFNG*, *IL1B*, *HBG*, *PCAT1*, *IL1R2*, *NANOG*, *OCT4* and *TERT*. At *IL1B*, *HBG*, *IL1R2*, *NANOG*, *OCT4* and *TERT*, E140L achieved approximately 3.51-, 4.18-, 5.87-, 8.75-, 10.21- and 3.26-fold higher activation, respectively, relative to WT dTasR, as indicated. Notably, D62L, which exhibited inconsistent genome-editing activity in its catalytically active form, substantially improved transcriptional activation at several loci, including *IL1B*, *HBG*, *IL1R2*, *NANOG* and *OCT4*. In contrast, combining E140L with E11R or D62L generally did not yield additive improvements and frequently reduced activation relative to E140L alone. The magnitude of activation varied among loci, with relatively modest improvements observed at *SOX2*, *HOTTIP* and *LIN28A*, highlighting the influence of target context on eTIGRa performance. (**o**) Aggregate comparison of transcriptional activation across the endogenous target panel. Activation efficiencies were normalized to the corresponding WT dTasR control at each locus to account for differences in baseline activation. Distributions of relative activation are shown for each engineered variant, with individual measurements overlaid. E11R, D62L and E140L exhibited approximately 1.67-, 1.90- and 2.20-fold improvements, respectively, relative to WT dTasR, as indicated. E140L demonstrated the strongest overall enhancement among the evaluated variants, whereas the E11R/E140L and E11R/D62L/E140L combinations did not provide further improvements. Individual data points represent independent replicates; bars indicate mean values, and error bars indicate ±SD. Statistical significance was determined on ΔCt values using a mixed-effects model (REML; effector variant × target locus) followed by Dunnett’s multiple comparisons test against WT dTasR (****P < 0.0001).

We first compared the transcriptional activation activities of wild-type TasR and the engineered variants across endogenous targets (Fig. 6c–n). The magnitude of transcriptional activation varied considerably among both TasR variants and target genes. Although several engineered variants exhibited enhanced transcriptional activation relative to wild-type TasR, the extent of improvement was dependent on the genomic target. Notably, E140L substantially enhanced transcriptional activation at *IL1B* and *HBG*, producing approximately 3.5-fold and 4.2-fold improvements relative to wild-type TasR, respectively (Fig. 6d,e). This enhancement extended to additional targets, including *IL1R2*, *NANOG*, and *OCT4*, where E140L increased transcriptional activation by approximately 5.9-fold, 8.8-fold, and 10.2-fold, respectively (Fig. 6g–i). Although the magnitude of improvement varied among targets, these results demonstrate that individual amino acid substitutions can substantially enhance the transcriptional activation capacity of TIGRa-Ultra.

As observed with TIGRi, the relative performance of engineered TasR variants differed considerably between transcriptional activation and DNA cleavage. Although the D62L mutant with no improvement in intracellular DNA cleavage activity (Fig. 2c–k), incorporating it into the TIGRa-Ultra architecture substantially enhanced transcriptional activation, outperforming E11R and E140L at several endogenous targets (Fig. 5c,e,f,i). This divergence reinforces that substitutions compromising nuclease performance or equilibrium DNA-binding affinity can still be advantageous when TasR is repurposed as a programmable DNA-binding scaffold. Whereas DNA cleavage requires tight target engagement and catalysis, transcriptional activation relies more heavily on productive scaffold geometry and the unhindered recruitment of transcriptional regulatory machinery.

We next investigated whether combining beneficial substitutions could further enhance transcriptional activation, as double-mutant combinations had proven optimal for both eTasR and eTIGRi. Surprisingly, stacking beneficial mutants did not improve activation beyond a single substitution; combinatorial variants, including E11R/E140L and D62L/E140L, generally exhibited reduced transcriptional activation compared with E140L alone across multiple endogenous loci (Fig. 6c–n). This observation suggests that the functional contributions of individual substitutions are not independent and that their combination may disrupt the molecular properties required for efficient transcriptional activation. One possible explanation involves a balance between DNA-binding interactions, TasR conformational dynamics, and the spatial positioning of the fused transcriptional activation domains. The E11R substitution, which introduces a positively charged residue, may strengthen electrostatic interactions with the negatively charged DNA phosphate backbone, potentially increasing target engagement or residence time. In contrast, E140L, located within the coiled-coil region of TasR, may influence conformational flexibility or dimer organization, thereby altering the orientation and accessibility of the NFZ and p65 activation domains. Although these effects could independently enhance transcriptional activation, their combination may constrain the conformational states required for productive recruitment of transcriptional machinery. Alternatively, changes in protein stability, expression, or nuclear localization may contribute to the diminished activity of combinatorial variants. While these possibilities remain to be experimentally established, the observed non-additivity indicates that mutations predicted to improve DNA recognition do not necessarily produce corresponding improvements in transcriptional output, highlighting the importance of coordinating target engagement with transcriptional effector function.

To identify the optimal variant for subsequent applications, we compared the overall transcriptional activation performance of engineered TasR variants across the complete panel of endogenous targets (Fig. 6o). Among the tested substitutions, E140L exhibited the strongest aggregate enhancement, with an approximately 2.2-fold improvement relative to wild-type TasR (P < 0.0001). E140L also demonstrated substantial improvements at several endogenous loci, including *IL1B*, *HBG*, *IL1R2*, *NANOG*, *OCT4*, and *TERT*, whereas other variants displayed more pronounced locus-dependent differences in activity^39^. Importantly, the superior performance of E140L relative to combinatorial variants indicates that incorporating additional beneficial substitutions does not necessarily improve transcriptional activation. Based on its overall performance across the evaluated endogenous genomic targets, we selected the E140L-containing TIGRa-Ultra system for subsequent studies, hereafter referred to as engineered TIGRa (eTIGRa). Together, these findings demonstrate that protein engineering can substantially improve TIGR–TasR-mediated transcriptional activation while revealing that the molecular determinants governing nuclease activity and transcriptional regulation are distinct. Moreover, the contrasting performance of D62L across these applications and the lack of additive effects among combinatorial substitutions underscore the importance of optimizing TasR variants for their specific functional contexts.

### AAV-mediated delivery of engineered TIGR–TasR enables versatile transcriptional regulation

The compact architecture of TIGR–TasR offers a potential advantage for viral delivery, a major consideration for the development of programmable gene-regulatory technologies. Having established broadly effective engineered variants for transcriptional interference (eTIGRi) and activation (eTIGRa), we next investigated whether these platforms could be accommodated within adeno-associated viral (AAV) vectors while retaining their regulatory activities. We designed self-contained AAV expression cassettes encoding the catalytically inactive TasR effector, transcriptional regulatory domains and a tigRNA array, enabling delivery of the programmable effector and its targeting components within a single vector.

For transcriptional interference, we constructed an approximately 4.3-kb AAV cassette containing a CMV-driven dTasR or engineered dTasR fused to the ZIM3-KRAB repression domain, together with nuclear localization signals, an internal ribosome entry site (IRES), a fluorescent reporter and an hU6-driven tigRNA array (Fig. 7a). The entire expression cassette was flanked by AAV inverted terminal repeats, allowing packaging into a single AAV vector. To evaluate functional repression following viral delivery, we packaged TIGRi constructs encoding wild-type dTasR, D62L, E140L, or eTIGRi into AAV8 and targeted the endogenous *Pcsk9* gene in mouse AML12 hepatocytes. Across the evaluated TasR variants, AAV-delivered TIGRi reduced relative *Pcsk9* expression to approximately 0.2–0.3 of the non-targeting control, corresponding to a substantial 70–80% knockdown (Fig. 7b and S8). Both wild-type and engineered dTasR variants supported robust transcriptional silencing following AAV8 delivery. Although eTIGRi achieved the greatest reduction in *Pcsk9* expression, the relatively modest differences among variants may reflect an upper limit on transcriptional repression under the experimental conditions tested. Collectively, these results demonstrate that the compact TIGRi architecture retains its functionality following AAV-mediated delivery and supports efficient repression of an endogenous gene in a hepatocyte-derived cellular model.

**Figure 7.**
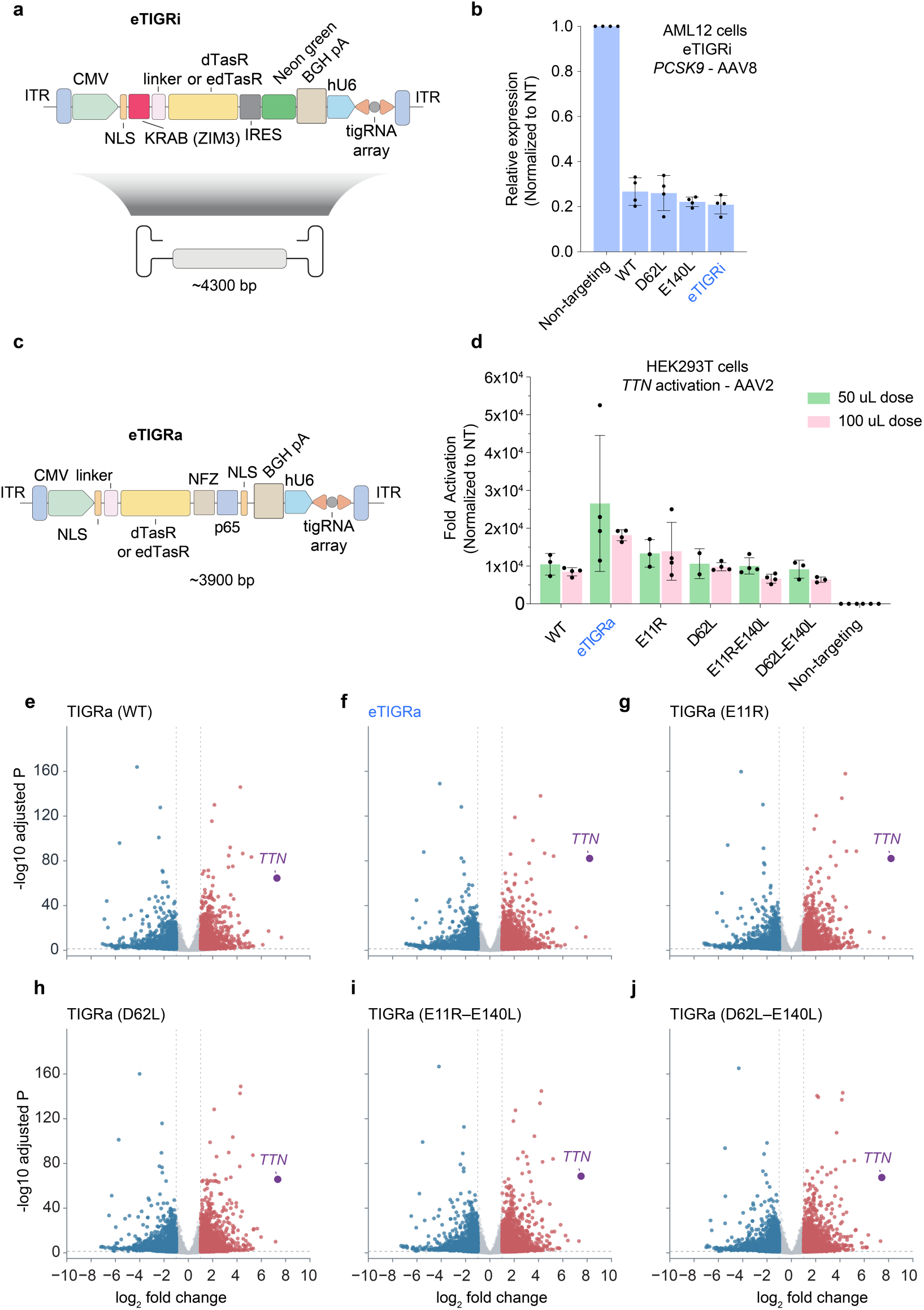
AAV-mediated transcriptional repression and activation using TIGRi and TIGRa systems. **(a)** Schematic of the AAV expression cassette encoding TIGRi or engineered TIGRi (eTIGRi), comprising an NLS, a ZIM3-derived KRAB repression domain, dTasR or engineered dTasR, and an IRES-linked NeonGreen reporter. **(b)** PCSK9 knockdown in AML12 cells following AAV8 delivery of TIGRi constructs containing WT, D62L, E140L, or E11K–D62L TasR, compared with a non-targeting control. **(c)** Schematic of the AAV expression cassette encoding TIGRa or engineered TIGRa (eTIGRa), comprising dTasR or engineered dTasR fused to NFZ and p65 activation domains. **(d)** RT-qPCR analysis of TTN activation in HEK293T cells following AAV2 delivery of WT or engineered TIGRa constructs at 50 μL or 100 μL vector volumes. TTN expression is presented as fold activation relative to the non-targeting control. Points represent individual measurements. **(e–j)** RNA-seq differential-expression analysis of HEK293T cells treated with AAV2-delivered TIGRa (WT) **(e)**, eTIGRa (E140L) **(f)**, TIGRa (E11R) **(g)**, TIGRa (D62L) **(h)**, TIGRa (E11R–E140L) **(i)**, or TIGRa (D62L–E140L) **(j)**, each compared with matched AAV2 non-targeting controls. Each point represents a gene. Red and blue indicate increased and decreased expression, respectively, meeting both a Benjamini–Hochberg-adjusted *P* < 0.05 and an absolute estimated log₂ fold change ≥ 1; gray indicates genes not meeting both thresholds. TTN is highlighted in purple. Dashed lines mark the significance and fold-change thresholds. Differential expression was assessed using DESeq2 with two-sided Wald tests. RNA-seq comprised three biological replicates per group, except TIGRa-E11R–E140L, for which two samples were available. RT-qPCR and RNA-seq were performed in separate experiments. ITR, inverted terminal repeat; CMV, cytomegalovirus promoter; NLS, nuclear localization signal; IRES, internal ribosome entry site; BGH pA, bovine growth hormone polyadenylation signal; WT, wild type. Individual data points represent independent replicates; bars indicate mean values, and error bars indicate ±SD.

We next extended our analysis to AAV-mediated transcriptional activation. We constructed an approximately 3.9-kb TIGRa expression cassette (Fig. 7c). The complete expression cassette was accommodated within a single AAV vector, without requiring separate vectors for the effector and guide RNA expression components. To evaluate AAV-mediated activation, we packaged the TIGRa constructs into AAV2 and targeted the endogenous *TTN* gene in HEK293T cells. Two viral input doses, corresponding to 50 and 100 μl of AAV preparation, were evaluated to examine the activity of each variant under different delivery conditions (Fig. 7d). All targeting constructs induced substantial *TTN* expression relative to the non-targeting control, demonstrating that AAV-delivered TIGRa retains potent transcriptional activation capability. Among the evaluated variants, E140L produced the strongest activation, reaching approximately 27,000-fold induction at the 50-μl dose and approximately 18,000-fold at the 100-μl dose. In comparison, wild-type dTasR achieved approximately 10,000-fold activation under the same conditions. The E11R, D62L, E11R/E140L and D62L/E140L variants also supported pronounced activation, although their activities were generally lower than that of eTIGRa (E140L). These findings are consistent with our earlier plasmid-based characterization, in which eTIGRa emerged as a broadly effective variant for transcriptional activation. Importantly, combining eTIGRa with additional substitutions did not further enhance *TTN* activation, reinforcing the context-dependent and non-additive effects of TasR engineering on transcriptional output.

To further characterize the transcriptional consequences of AAV-mediated TIGRa activation, we performed transcriptome-wide RNA sequencing following *TTN* targeting with wild-type and engineered TIGRa constructs (Fig. 7e–j and S9). Differential gene-expression analysis revealed distinct transcriptional responses across the evaluated variants, with *TTN* consistently emerging among the most significantly upregulated transcripts. The wild-type TIGRa construct induced pronounced *TTN* upregulation (Fig. 7e), whereas E140L produced an especially strong response, with *TTN* exhibiting an approximately 6-log2-fold increase in expression and high statistical significance (Fig. 7f). E11R similarly supported substantial *TTN* induction (Fig. 7g), while D62L, E11R/E140L and D62L/E140L also increased *TTN* expression, albeit with differences in the magnitude and statistical significance of the response (Fig. 7h–j and S9).

Beyond *TTN*, the RNA-sequencing profiles revealed additional differentially expressed transcripts, indicating that targeted activation was accompanied by broader changes in cellular gene expression. The magnitude and distribution of these changes varied among the engineered variants, suggesting that TasR sequence modifications can influence transcriptional outcomes beyond the intended target. However, these data alone do not distinguish direct off-target recruitment from secondary transcriptional responses arising from strong *TTN* activation. Additional non-targeting controls and analyses of predicted genomic binding sites would be required to resolve the origins of these transcriptomic changes. Nevertheless, the reproducible enrichment of *TTN* among the most strongly induced transcripts supports the capacity of AAV-delivered TIGRa to drive substantial expression of an endogenous target gene.

Together, these results demonstrate that the hypercompact TIGR–TasR architecture is compatible with single-vector AAV delivery of both transcriptional repression and activation systems. AAV8-delivered TIGRi achieved approximately 70–80% repression of endogenous *Pcsk9* in mouse hepatocytes, whereas AAV2-delivered TIGRa enabled strong *TTN* activation in human cells, with transcriptome-wide analysis independently confirming target induction. These findings extend the utility of engineered TIGR–TasR beyond plasmid-based applications and establish its potential as a compact, versatile and virally deliverable platform for programmable gene regulation. By accommodating distinct regulatory modalities within a single AAV vector, TIGR–TasR provides a promising foundation for future therapeutic strategies requiring targeted enhancement or suppression of endogenous gene expression.

## Discussion

The discovery of TIGR–Tas systems has expanded the repertoire of programmable RNA-guided DNA-targeting mechanisms beyond canonical CRISPR–Cas nucleases. Their compact architecture, unique bipartite guide RNA organization, and PAM-independent target recognition offer attractive properties for genome engineering, yet the relatively limited activity of native TasR in mammalian cells has constrained its broader application^23^. Here, we establish a systematic framework for engineering TIGR–TasR and demonstrate that its capabilities can be substantially expanded through the integration of structure-guided rational design, machine learning-assisted evolution, biochemical characterization, and high-throughput functional screening. Importantly, our findings extend beyond improvements in nuclease activity. By identifying broadly effective engineered variants for DNA cleavage, transcriptional interference, and transcriptional activation, we demonstrate that a single hypercompact DNA-targeting scaffold can be optimized to support distinct genome-engineering functions. Combined with its compatibility with single-vector AAV delivery, these advances position TIGR–TasR as a promising addition to the expanding toolkit of programmable genetic technologies.

A central advance of this study is the demonstration that the activity of a recently discovered RNA-guided DNA-targeting system can be substantially improved through complementary computational and experimental engineering strategies. Unlike CRISPR nucleases, TasR recognizes opposing strands of target DNA through a dual-spacer tigRNA and functions as a dimeric ribonucleoprotein complex. This architecture presents an unusual engineering challenge because productive cleavage likely depends on coordinated nucleic acid recognition, protein–protein interactions, and conformational transitions between the two TasR subunits. Structure-guided analysis identified residue E11 as a promising engineering site, while subsequent machine learning-assisted evolution independently recovered E11R and identified additional beneficial substitutions, including D62L and E140L. Furthermore, combinatorial engineering yielded a mean 2.49-fold increase in indel efficiency, demonstrating that substantial functional gains can be achieved without increasing the molecular size of the effector. This distinction is especially important for compact genome editors, where adding auxiliary domains or enlarging protein architectures can compromise the delivery advantages that initially motivated their development.

Our biochemical analyses provide additional insight into how individual substitutions influence TasR function. Engineered variants exhibited accelerated DNA cleavage kinetics and altered apparent target-binding affinities, with E11R displaying particularly strong DNA engagement and E140L-containing variants exhibiting rapid cleavage. These observations suggest that improvements in genome-editing activity can arise through distinct biochemical contributions rather than a single mechanism of enhanced DNA binding. In particular, the incomplete correspondence between apparent binding affinity and cleavage kinetics, as exhibited by D62L, indicates that target recognition alone does not determine the efficiency of productive DNA cleavage. Mutations may additionally influence conformational transitions, ribonucleoprotein organization, or catalytic activation after DNA engagement. Given the dimeric architecture of TasR, modifications affecting intersubunit communication or the relative positioning of protein domains may be particularly consequential. Although the available biochemical data support functional differences among variants, additional structural and kinetic investigations will be required to determine the molecular basis of these effects. Nevertheless, our findings establish that the intrinsic biochemical properties of TasR are amenable to protein engineering and provide a foundation for further mechanistic optimization.

An important finding is that enhanced activity at individual genomic loci does not necessarily translate into broadly improved performance across different target sequences. Although the E11R/D62L/E140L triple mutant exhibited strong editing activity during initial optimization, expanded evaluation across endogenous loci identified E11R/E140L as the most consistently effective variant. The diminished performance of D62L-containing combinations at several targets illustrates the importance of genomic context and demonstrates that beneficial substitutions are not universally additive. This observation has broader implications for engineering programmable nucleases. Optimization based on a limited number of reporter constructs or genomic targets may preferentially identify variants that perform well under particular sequence or cellular conditions, rather than variants with broadly transferable activity. By systematically evaluating engineered TasR across multiple endogenous loci, we distinguish target-specific improvements from more generalizable enhancements and identify a variant with stronger aggregate performance. These results support incorporating target diversity into the experimental objectives of future protein-engineering campaigns, particularly when the intended applications span multiple genes or therapeutic indications.

The high-throughput eTasR screen extends this framework by providing a quantitative map of the sequence determinants governing editing activity across 11,998 guide–target pairs. Crucially, detectable editing occurred across all four nucleotide identities at every position of the 18-nucleotide target, empirically confirming that eTasR operates as a genuinely PAM-independent nuclease even as local sequence context modulates cleavage efficiency. Consistent with the symmetric, homodimeric architecture of TasR, single-nucleotide preferences were strongly mirrored across the two target halves, indicating that both tigRNAs spacer segments experience shared structural constraints. Beyond additive positional effects, combinatorial sequence dependencies across the central target junction substantially shaped editing outcomes, yielding practical tigRNA design rules such as avoiding homotypic dinucleotides at the 9–10 boundary to maximize activity. The observed sequence relationships may reflect constraints associated with RNA–DNA heteroduplex formation, local DNA unwinding, coordinated target recognition, or sequence-biased cellular DNA repair. However, statistical associations between nucleotide combinations and indel frequency do not by themselves demonstrate direct physical interactions between specific DNA bases or protein residues, underscoring the need for targeted biochemical and structural studies to establish their precise molecular origins.

A further advance is the demonstration that TasR engineering can improve transcriptional regulation in addition to DNA cleavage. By incorporating engineered catalytically inactive TasR variants into transcriptional repression and activation architectures, we identified substitutions that enhanced gene regulation across multiple reporter and endogenous targets. Notably, the most effective variants differed between applications: E11R/E140L provided broadly improved DNA cleavage, E11K/D62L exhibited particularly strong transcriptional repression in the optimized KRAB architecture, and E140L emerged as the most broadly effective transcriptional activator across the evaluated endogenous genes (eTasR, eTIGRi, and eTIGRa, respectively). These findings highlight an important distinction between the intrinsic DNA-targeting properties of a programmable effector and its performance within a particular functional architecture. Efficient DNA cleavage requires the formation of a catalytically competent target-bound complex, whereas transcriptional regulation additionally depends on the spatial organization and functional recruitment of regulatory machinery. Consequently, substitutions that improve one molecular output may have different effects when the same DNA-targeting scaffold is coupled to another effector domain.

Beyond the magnitude of transcriptional repression, the persistence and reversibility of gene silencing are important considerations when selecting a programmable gene regulation strategy. Whereas epigenetic editing systems such as CRISPRoff are designed to establish durable transcriptional memory following transient effector expression^6,40^, CRISPRi-based approaches generally rely on sustained effector expression to maintain transcriptional repression. Although persistent epigenetic silencing may be advantageous for applications requiring long-term suppression of disease-associated genes, CRISPRi-like approaches may be preferable when permanent or heritable silencing is undesirable. Such applications include the transient suppression of genes with context-dependent physiological functions, the regulation of dosage-sensitive genes, and the investigation of gene functions during specific developmental or disease states. In this context, TIGRi represents a compact alternative for programmable transcriptional repression without an explicitly engineered DNA methylation module. Future studies examining the persistence and reversibility of TIGRi-mediated repression following effector withdrawal will be important for defining its suitability for these applications.

The exceptionally small size of TasR provides a direct connection between these engineering advances and the practical requirements of therapeutic delivery. Although compact RNA-guided nucleases have attracted considerable interest as alternatives to larger Cas proteins, the utility of a small effector ultimately depends on whether it can accommodate the additional components required for a functional application. At 331 amino acids, ParTasR preserves substantial packaging capacity for regulatory domains, nuclear localization signals, expression elements, and guide RNA arrays within the ∼4.7 kb limit of AAV vectors. We demonstrate that both eTIGRi (∼4.3 kb) and eTIGRa (∼3.9 kb) are readily accommodated within single-vector AAV architectures, with AAV8-mediated eTIGRi achieving approximately 70–80% repression of endogenous *Pcsk9* in AML12 cells and AAV2-mediated eTIGRa driving up to ∼27,000-fold activation of endogenous *TTN* in HEK293T cells. Together, these results demonstrate that engineered TasR scaffolds preserve single-vector AAV compatibility across both transcriptional repression and enhanced activation, expanding viral delivery of compact TIGR effectors to bidirectional gene regulation.

Several challenges remain before engineered TIGR–TasR can be translated into a broadly applicable therapeutic technology. First, although our engineered variants substantially improve indel efficiency relative to wild-type TasR, absolute indel frequencies remain variable across genomic targets and may be lower than those achieved by extensively optimized CRISPR nucleases (e.g., Cas9) at favorable sites. However, amplicon-measured indel frequencies may underestimate actual intracellular cleavage by TasR, as staggered double-strand breaks (or asynchronous single-strand nicks generated by the dimeric complex) could undergo error-free re-ligation without leaving detectable indels. Nevertheless, further improvements in activity and guide design will be important, particularly for therapeutic applications requiring high indel efficiencies. Second, while our high-throughput screen illuminated on-target sequence preferences, the determinants of genome-wide specificity remain incompletely characterized. The bipartite target recognition mechanism raises intriguing possibilities for mismatch discrimination, but a dual-spacer architecture should not be assumed to confer greater specificity without direct experimental validation. Comprehensive off-target profiling, assessment of mismatch tolerance, and evaluation of unintended genomic alterations will be necessary to establish the safety of active TasR variants. Third, transcriptional activation and repression may produce indirect downstream expression changes, making it important to distinguish direct off-target recruitment from secondary consequences of perturbing the intended gene. Finally, although AAV compatibility is an important delivery advantage, *in vivo* efficacy, long-term expression of programmable effectors, tissue tropism, immune responses, and constraints on repeat dosing remain relevant considerations. These challenges are not unique to TIGR–TasR, but addressing them will be essential for defining where this technology offers the greatest advantage over established genome-engineering approaches. Overall, by uniting PAM-independent targeting, quantitative sequence-design principles, and single-vector AAV compatibility on top of a 331-amino-acid scaffold, eTasR, eTIGRi, and eTIGRa establish a versatile foundation for compact genome editing and programmable gene regulation.

## Methods

### Plasmid construction and general cloning methods

Synthetic oligonucleotides and double-stranded DNA fragments were obtained from Integrated DNA Technologies (IDT), Twist Bioscience, and Ansa Biotechnologies. DNA fragments and plasmid backbones were amplified by PCR using PrimeSTAR GXL Premix Fast (Takara Bio, R053A), and cloning was performed using NEBuilder HiFi DNA Assembly Master Mix (New England Biolabs). Site-directed mutagenesis was carried out to introduce individual amino acid substitutions and generate engineered ParTasR variants using an in-house kinase–ligase–DpnI (KLD) reaction mixture comprising T4 polynucleotide kinase (PNK), T4 DNA ligase, and DpnI. Following assembly or mutagenesis, plasmids were introduced into chemically competent Stellar competent cells (Takara Bio, 636763) for propagation. Plasmids encoding active TasR and its transcriptional interference (TIGRi) and activation (TIGRa) derivatives were purified using the ZymoPURE II Plasmid Midiprep Kit (Zymo Research, D4201) for subsequent transfection into mammalian cells. For large-scale plasmid production required for adeno-associated virus (AAV) packaging, plasmid DNA was prepared at the mega- or gigaprep scale using an in-house plasmid purification buffer system in combination with EconoSpin Plasmid Plus Giga Spin Columns (Epoch Life Science, 2040-PlusGiga-050). The sequence integrity of all plasmid constructs was confirmed by whole-plasmid long-read sequencing using Oxford Nanopore Technologies technology before their use in downstream experiments.

Expression plasmids encoding tigRNA guides were constructed by cloning insert duplexes the BbsI sites of hU6-crRNA backbone.The backbone was linearized with BbsI-HF (New England Biolabs) at 37 °C for 12 h, heat-inactivated at 65 °C for 20 min, and gel-purified using a QIAquick Gel Extraction Kit (Qiagen). Insert duplexes shorter than 100 bp were generated by phosphorylation and thermal annealing of single-stranded oligonucleotides (Integrated DNA Technologies). For tigRNA, inserts were synthesized as double-stranded gene fragments (eBlocks, Integrated DNA Technologies) and digested with BsaI-HF (New England Biolabs) to generate overhangs compatible with the BbsI insertion site. Linearized backbone and compatible insert duplexes were ligated using Instant Sticky-end Ligase Master Mix (New England Biolabs, M0370L) at room temperature for 5 min.

### Mammalian cell culture

HEK293T, AML12, and K562 cell lines were obtained from the American Type Culture Collection (ATCC, Cat# CRL-1573, CRL-2254, and CCL-243, respectively). Lenti-X™ 293T and AAVpro® 293T Cell Lines were obtained from Takara Bio (Cat# 632180 and #632273, respectively). Primary fibroblasts were obtained from Coriell Institute (GM03813).

HEK293T, Lenti-X™ 293T and AAVpro® 293T cell lines were maintained at 37 °C in a humidified incubator with 5% CO₂ and cultured in Dulbecco’s modified Eagle’s medium (Gibco, #11995065) supplemented with 10% fetal bovine serum and 1X penicillin–streptomycin. Cells were passaged every 3–4 days to maintain logarithmic growth and were used for experiments at low passage numbers.

Human chronic myelogenous leukemia K562 cells were maintained in RPMI-1640 medium (Gibco, #11875093) containing 25 mM HEPES and 2.0 g/L sodium bicarbonate, supplemented with 10% fetal bovine serum (FBS), 2 mM L-glutamine, and 1X penicillin–streptomycin. Cells were cultured in suspension at 37 °C in a humidified incubator with 5% CO₂. Cell density was routinely monitored and maintained between 2.5 × 10⁵ and 1 × 10⁶ cells/mL by dilution with fresh complete medium or subculturing at least every other day. Cultures were maintained at approximately 80–95% viability during routine propagation determined by SafeCount™ Cell Viability Stain (Thermofisher, A40008024).

Mouse hepatocyte AML12 cells were maintained in DMEM:F12 medium (Gibco, #11320033) supplemented with 10% fetal bovine serum, 10 µg/mL insulin, 5.5 µg/mL transferrin, 5 ng/mL selenium, and 40 ng/mL dexamethasone. Cells were cultured at 37 °C in a humidified incubator containing 5% CO₂.

Human GM03813 fibroblasts (Coriell Institute for Medical Research), derived from an individual with spinal muscular atrophy (SMA) type II and harboring a homozygous deletion of exons 7 and 8 of the *SMN1* gene, were maintained in Eagle’s Minimum Essential Medium (ATCC, #30-2003) containing, non-essential amino acids, and 2 mM L-glutamine, supplemented with 20% fetal bovine serum, and 1X penicillin–streptomycin. Cells were cultured at 37 °C in a humidified incubator with 5% CO₂ under ambient oxygen conditions. Cultures were routinely passaged at a 1:5 split ratio to maintain cell growth.

All cell lines were routinely tested and confirmed to be negative for mycoplasma contamination (ATCC, Cat# 30-1012K). Cells were handled in accordance with institutional biosafety guidelines.

### Flow cytometry and FACS

For flow cytometric analysis and fluorescence-activated cell sorting (FACS), cultured cells were dissociated using trypsin and resuspended in Dulbecco’s modified Eagle medium (DMEM) supplemented with 10% fetal bovine serum (FBS). Flow cytometric measurements were acquired using an Attune flow cytometer (Thermo Fisher Scientific), whereas cell sorting was performed using an SH800S Cell Sorter equipped with a 100-µm sorting chip (Sony Biotechnology, #LE-C3210). Fluorescent proteins were detected using their respective excitation lasers and emission filters. BFP fluorescence was measured using a 405-nm laser with a 450/50-nm bandpass filter, EGFP fluorescence was detected using a 488-nm laser with a 525/50-nm bandpass filter, and mCherry fluorescence was measured using a 561-nm laser with a 665/30-nm bandpass filter. Where necessary, fluorescence compensation was applied to minimize spectral overlap between detection channels. Cell populations were initially gated based on forward and side scatter (FSC-A and SSC-A) to exclude cellular debris, followed by singlet discrimination using FSC-A and FSC-H. Fluorescence-positive and -negative populations were subsequently identified relative to appropriate control samples. For cell sorting, the desired populations were collected into fresh culture medium and expanded for downstream experiments. Flow cytometry data were processed and analyzed using Attune Cytometric Software (version 5.2.0), as appropriate.

### Generation of K562 cells stably expressing engineered TasR (eTasR)

To establish a stable cell line for pooled TasR screening, K562 cells were transduced with lentiviral particles encoding engineered TasR (eTasR) and enhanced green fluorescent protein (EGFP) linked by an internal ribosome entry site (IRES) at a multiplicity of infection (MOI) of approximately 0.3. Following transduction, cells were maintained in culture for 7 days to allow stable transgene expression. EGFP-positive cells, serving as a surrogate marker for eTasR expression, were subsequently enriched by fluorescence-activated cell sorting (FACS) using a Sony SH800S Cell Sorter (Sony Biotechnology). To further eliminate EGFP-negative cells and minimize background populations, a second round of fluorescence-based sorting was performed to obtain a highly enriched EGFP-positive population. The resulting K562-eTasR stable cell line was expanded and maintained for subsequent pooled genetic screening experiments.

### Transfection of TasR in mammalian cells

HEK293T cells were seeded in 24-well plates at a density of 100,000 cells per well in 500 µL of DMEM supplemented with 10% (v/v) FBS without antibiotics. Transfections were performed in quadruplicate 16–24 h post-seeding at approximately 70–80% confluence. Cells were transfected with the TransIT-X2 Dynamic Delivery System (Mirus Bio). For each well, 250 ng of the tigRNA expression plasmid and 750 ng of the ParTasR expression plasmid were diluted in Opti-MEM I Reduced Serum Medium (Gibco) to a total volume of 52.5 µL. Following the addition of 1.5 µL of Transit-X2, the transfection mixtures were mixed via pipette and incubated at room temperature for 20 minutes. The transfection mixture was added directly to the cell culture medium and the plates were rocked in a cross-wise motion to ensure even distribution.

### Genomic DNA library preparation and targeted amplicon deep sequencing

At 72 h post-transfection, culture media was aspirated and the cells were incubated in 150 µL of lysis buffer at 37 °C for 2 h. The lysis buffer consisted of 10 mM Tris pH 8.0 (Gibco, AM9855G), 0.05% SDS (Invitrogen, 15553027), 25 μg ml−1 proteinase K (Invitrogen, AM2546) and nuclease-free water (Invitrogen, AM9939). The gDNA extract was then transferred to 96-well plates, sealed with adhesive film (Thermo Fisher Scientific, 4306311), and incubated at 98 °C for 10 min to inactive proteinase K.

Amplicons spanning the target genomic sites were generated in a two-step PCR protocol using MegaFi Pro Fidelity 2X PCR MasterMix (Applied Biological Materials, G887) in 15-µL reaction volumes. In PCR 1, 1 µL of gDNA from each sample was amplified with 0.5 µM of forward and reverse primers containing Illumina adapter overhangs. PCR cycling conditions consisted of 95°C for 5 min; 35 cycles of 95°C for 15 s, 58-63 °C for 15 s depending on primer melting temperature, and 72 °C for 40 s; followed by a final extension.

In PCR 2, 1.5 µL of unpurified PCR 1 product from each sample was amplified with 0.5 µM forward and reverse primers containing a unique combination of Illumina Barcodes. Cycling conditions for PCR 2 were identical to PCR 1 but limited to 9 amplification cycles. For the pooled DNA library, 3 µL of PCR 2 products with matching amplicon length were combined and resolved on a 1% (w/v) agarose gel. The expected amplicon band was excised and purified using a QIAquick gel extraction kit (Qiagen, 28704) followed by a second round of purification using QIAquick PCR Purification (Qiagen, 28104). The concentration of the DNA was measured with a Qubit dsDNA high-sensitivity assay kit (Invitrogen, Q32851) and normalized to 4 nM before loading. Genomic DNA libraries were sequenced on an Illumina MiSeq i100 System using a 300-cycle reagent kit (1 x 300bp single-end.

Demultiplexed single-end reads were processed using an automated pipeline adapted from Skopintsev, P, et. al^41^. Adapter trimming and quality filtering were performed using fastp^42^. Reads underwent 5′ and 3′ sliding-window quality trimming (window size = 4 bp, mean Phred score < 30), and reads containing more than 30% of bases with a Phred score below 30 were discarded. Filtered reads were aligned to the reference amplicon and analyzed for indel frequencies using CRISPResso2 with well-specific guide RNA annotations^43^. To quantify cleavage-derived edits, the quantification window was set to a width of 20 bp centered 9 bp upstream of the reference anchor (--quantification_window_center −9, --quantification_window_size 20). Indel efficiency was calculated as the percentage of aligned reads containing insertions or deletions within the quantification window relative to the total number of aligned reads. Samples yielding fewer than 5,000 total reads or an alignment rate below 50% were excluded from downstream analysis.

### Structure-informed engineering and EvolvePro-guided optimization of ParTasR

Computationally guided protein engineering was performed using the EvolvePro framework (https://github.com/idmjky/EvolvePro)^28^, implemented on Princeton University’s Della high-performance computing cluster. A comprehensive single-substitution library spanning the entire ParTasR amino acid sequence was generated in silico using a custom Python script. Each sequence variant was subsequently represented by numerical embeddings derived from the ESM2 transformer-based protein language model.

For the initial experimental dataset (round 0), candidate mutations were identified through structure-guided analysis. The AlphaFold2-predicted structure of apo-ParTasR was superimposed onto the experimentally determined TaTasR–tigRNA–dsDNA ternary complex (PDB: 9MTY) to identify residues potentially involved in DNA recognition. Thirty substitutions were prioritized at positions near the target DNA, with the objective of strengthening protein-tigRNA-DNA interactions. These variants were experimentally assessed for genome-editing activity at the endogenous *CXCR4* locus, with editing frequencies (indels) determined by targeted amplicon deep sequencing.

The resulting experimental measurements were incorporated into the EvolvePro workflow to guide subsequent rounds of sequence optimization. In each iteration, candidate substitutions were prioritized using the computational predictions and experimentally validated to inform the following design cycle. This iterative engineering strategy was continued for five EvolvePro-guided rounds. Mutations associated with improved editing performance were subsequently combined to produce variants carrying two, three, four, or five amino acid substitutions. The resulting combinatorial mutants were evaluated for editing activity using the same experimental assay.

### Protein expression and purification

Coding sequences corresponding to wild-type ParTasR and its engineered derivatives were inserted into the pET-Cas9-NLS-6xHis expression vector (Addgene #62933; provided by David Liu)^44^. Recombinant plasmids were introduced into Rosetta^2^(DE3) Singles competent *Escherichia coli* cells (MilliporeSigma, #71400). Individual transformants were cultured overnight in LB medium at 37 °C and subsequently expanded into 2 L of Terrific Broth. Cultures were maintained at 37 °C with agitation until the optical density at 600 nm (OD600) reached 0.8–1.0. Following a 15–30 min incubation on ice, recombinant protein production was initiated by adding isopropyl β-D-1-thiogalactopyranoside (IPTG) to a final concentration of 0.5 mM. Protein expression proceeded for 14–18 h at 20 °C.

Bacterial pellet was collected by centrifugation at >4,000 × g for 10 min and suspended in lysis buffer containing 50 mM Tris-HCl (pH 8.0), 500 mM NaCl, 20 mM imidazole, 1 mM TCEP-HCl, and 5% glycerol. The suspension was supplemented with 1 mM phenylmethylsulfonyl fluoride (PMSF), 500 µg/mL lysozyme, and 0.05 mg/mL DNase I before disruption by sonication. Insoluble material was removed by centrifugation at 40,000 × g for 45 min at 4 °C. The soluble fraction was passed through a filter and applied to a Ni²⁺-NTA affinity column connected to an NGC Quest 10 Plus chromatography system (Bio-Rad). Following sample loading, the column was washed with 20 mM Tris-HCl (pH 8.0), 500 mM NaCl, and 1 mM DTT. His-tagged proteins were subsequently recovered using an elution buffer of identical composition supplemented with 300 mM imidazole.

Affinity-purified fractions were concentrated and mixed at a 1:1 volume ratio with a buffer containing 50 mM Tris-HCl (pH 7.5), 250 mM NaCl, 1 mM DTT, and 5% glycerol. The resulting samples were further resolved by heparin affinity chromatography using a HiTrap Heparin HP column, with protein elution achieved through a linear NaCl gradient spanning 150 mM to 2 M. The high-salt buffer contained 50 mM Tris-HCl (pH 7.5), 2 M NaCl, 1 mM DTT, and 5% glycerol. Fractions corresponding to the major elution peaks were examined by SDS–PAGE, and those exhibiting the highest purity were combined.

Where additional polishing was necessary, pooled protein fractions were concentrated and processed by size-exclusion chromatography on an ENrich SEC 650 10 × 300 column (Bio-Rad, #7891650). Purified proteins were subsequently exchanged into a storage buffer comprising 50 mM Tris-HCl (pH 7.5), 500 mM NaCl, 2 mM DTT, and 5% glycerol. Samples were concentrated, divided into aliquots, rapidly frozen in liquid nitrogen, and maintained at −80 °C. For subsequent biochemical experiments, protein preparations were diluted into an alternative storage buffer containing 50 mM Tris-HCl (pH 7.5), 150 mM NaCl, 2 mM DTT, and 50% glycerol and kept at −20°C until use.

### Electrophoretic mobility shift assays (EMSA)

Native electrophoretic mobility shift assays (EMSAs) were conducted to characterize the assembly of ParTasR ribonucleoprotein (RNP) complexes and their association with target double-stranded DNA (dsDNA). Binding reactions were prepared in a final volume of 30 µL using purified ParTasR and 3’-Cy3-labeled tigRNA in 1× NEBuffer 3.1 at different concentrations. RNP assembly was allowed to proceed at 42°C for 15 min. To examine ternary complex formation, 50 nM 60-bp target dsDNA substrate labeled with FAM at the 5′ end and Cy5 at the 3′ end was introduced into the preassembled RNP mixture, followed by an additional 30 min incubation at 42°C.

Following complex formation, samples were supplemented with native gel loading dye (NEB, B7025S) and separated by electrophoresis on 10% Criterion TBE polyacrylamide gels (Bio-Rad, #3450047) using 0.5× TBE as the running buffer. Electrophoresis was performed with the gel apparatus maintained on ice and protected from light to limit fluorophore photobleaching. Fluorescent signals corresponding to tigRNA and dsDNA were acquired using an Azure Biosystems 600 imaging system, with Cy3 fluorescence used to detect tigRNA and FAM and Cy5 fluorescence used to monitor the DNA substrate.

K_d,app_ were measured based on band analysis using imageJ. Because these values were derived from electrophoretic mobility shifts of ribonucleoprotein–DNA complexes, they represent apparent binding parameters under the assay conditions rather than direct measurements of equilibrium affinity or DNA residence time. In particular, the presence of multiple shifted species and the potential contribution of DNA cleavage to complex distributions warrant caution when interpreting these measurements as intrinsic binding constants.

### *In vitro* cleavage assay

*In vitro* cleavage reactions were performed as a 360-µL master reaction in a 1.7-mL RNase-free microcentrifuge tube to enable multi-time-point sampling. Purified ParTasR proteins were initially diluted to 10 µM in a protein storage buffer (300 mM NaCl, 10 mM Tris-HCl, 0.1 mM EDTA, 1 mM DTT, and 50% Glycerol, final pH 7.4 at 25°C). To assemble the RNP complexes, 100 nM ParTasR protein and 120 nM tigRNA were pre-incubated in 1× NEBuffer 3.1 (New England Biolabs) at 42 °C for 15 min. Following RNP assembly, dsDNA target was added to a final concentration of 6.3 nM and the master reaction was vortexed and briefly centrifuged. At indicated time points (0, 1, 2, 3, 4, 5, 10, 15, 20, and 30 min), 30-µL aliquots were transferred to a 200 µL PCR tube pre-loaded with 1.5 µL of proteinase K and 2.5 µL of 0.5 M EDTA to quench and deproteinize the reaction. Following collection of all timepoints, samples were incubated at 37°C for 15 min to complete Proteinase K digestion, then resolved on a 1.5% (w/v) agarose gel pre-stained with SYBR Safe DNA Gel Stain (Invitrogen, S33102) at 160 V for 60 min. The gel was imaged on an Azure 600 (Azure Biosystems) configured for SYBR Safe nucleic acid detection with a manual 1-s exposure. Band intensities were calculated using ImageJ following rolling ball background subtraction with a radius of 50 pixels. The cleavage fraction was calculated as the sum of the cleaved product band intensities divided by the total intensity of all bands (cleaved products plus uncleaved substrate) in the respective lane.

### Construction of the self-targeting tigRNA library

The self-targeting tigRNA library was constructed by were cloned into pAC025 (a gift from Brittany Adamson, Addgene #227597)^33^. The resulting library backbone contained a mouse U6 promoter driving tigRNA expression, followed by a poly(T) transcriptional terminator, a 12-nucleotide randomized barcode, and an 82-bp target sequence harboring an 18-nt protospacer positioned centrally within the target region. The plasmid additionally retained a selection and fluorescence reporter cassette comprising an EF1α promoter, puromycin resistance gene (PuroR), T2A self-cleaving peptide, and TagBFP. A pooled oligonucleotide library encoding the variable tigRNA and corresponding target sequences was synthesized by Twist Bioscience, with terminal homology regions designed to overlap the pAC025-derived plasmid backbone. Library assembly was performed using circular polymerase extension cloning (CPEC) with NEBNext Q5 Ultra II Master Mix (New England Biolabs, M0544X). Following assembly, the reaction products were purified using AMPure XP Beads (Beckman Coulter, A63881) beads and introduced into Stellar electrocompetent cells (Takara Bio, 636765). Bacterial transformants were collected and pooled to preserve library diversity, then expanded overnight in 300 mL LB medium. Plasmid DNA was subsequently isolated from the pooled culture by maxiprep for downstream experiments.

### Lentiviral production and transduction for pooled TasR screening

Lentiviral particles carrying the pooled TasR screening library were produced in Lenti-X 293T cells using a three-plasmid packaging system. For large-scale viral production, cells were cultured in T225 flasks and co-transfected with the lentiviral transfer library and packaging plasmids psPAX2 (Addgene #12260) and pMD2.G (Addgene #12259). Transfections were carried out using Lipofectamine 3000 and P3000 Enhancer (Thermo Fisher Scientific, #L3000008), with plasmid DNA and transfection reagents diluted in Opti-MEM I Reduced Serum Medium (Gibco, #31985062) according to the manufacturer’s instructions. At 6 h post-transfection, the culture medium was replaced with D10 medium (DMEM with 10% FBS and 1x Penstrep), and cells were maintained for an additional 48– 60 h to allow lentiviral production. Virus-containing supernatants were subsequently harvested and clarified by centrifugation at 4,000 × g for 10 min at 4 °C, followed by filtration through a 0.45-µm PES membrane to remove residual cellular debris. Lentiviral particles were further concentrated using the Lenti-X Concentrator (Takara Bio, 631231) according to the manufacturer’s protocol. Concentrated viral particles were resuspended in 1× phosphate-buffered saline (PBS), aliquoted, and stored at −80 °C until use. Viral titers were quantified using the qPCR Lentivirus Titer Kit (Applied Biological Materials, #LV900).

### TasR Screen

For pooled library transduction, K562 cells stably expressing eParTasR were infected with concentrated lentiviral preparations at a multiplicity of infection (MOI) of 0.3 to minimize multiple viral integrations per cell. To improve transduction efficiency, cells were subjected to spinfection for 1.5 h at 1200xg at room temperature with addition of TransduceIT Transduction Reagent (Mirus Bio, #MIR6620) at a final concentration of 10 µg/mL in D10 medium. Five days after transduction (counted as day 0), the cells were subjected to puromycin selection at 2 ug/mL, 100×10^6^ cells were harvested at multiple time points.

Genomic DNA (gDNA) was isolated from approximately 1 × 10⁸ cells per biological replicate using the Gentra Puregene Cell Kit (Qiagen, 8 × 10⁸ cell format) according to the manufacturer’s protocol. Integrated lentiviral library elements were subsequently amplified by PCR amplification to generate sequencing-ready amplicons. For each replicate, PCR amplification was distributed across 60–100 individual reactions (100 µL per reaction) using NEBNext Ultra II Q5 Master Mix (New England Biolabs, #M0544X). Each reaction contained 9 µg of gDNA and 0.1 nmol of each amplification primer. The forward primer annealed within the mouse U6 promoter, whereas the reverse primer targeted the i7 adapter region and incorporated an 8-nt Illumina sample index. Thermocycling was performed with an initial denaturation at 98 °C for 1 min, followed by 22 cycles of 98 °C for 10 s, 65 °C for 30 s, and 72 °C for 45 s, and a final extension at 72 °C for 5 min.

Following amplification, PCR products were purified using SPRIselect magnetic beads and quantified with a Qubit 4 Fluorometer. Purified amplicons were combined at equimolar ratios, and library fragment size and quality were assessed using an Agilent 2100 Bioanalyzer (Agilent Technologies, #G2939B). Sequencing was performed on an Illumina NovaSeqX platform using a NovaSeq X Series 1.5B (300 Cyc) reagent kit (Illumina, #20104705) with a paired-end configuration consisting of 184 cycles for read 1 (R1), 8 cycles for index 1 (I1), and 144 cycles for read 2 (R2). A custom sequencing primer (oSL055) was used for R1 to capture the tigRNA-encoding region, while I1 identified the sample-specific i7 index. R2 was used to recover the corresponding DNA target sequences and associated molecular barcodes.

### Computational analysis of the pooled screen

Paired-end reads were assessed using FastQC and analyzed with a custom Python pipeline against 11,998 designed constructs. Reads were assigned by their 12-nt barcode, allowing uniquely resolvable single-base substitutions. Barcode and target bases required Phred scores ≥20, and at least one mate had to span the complete target between the expected sequence anchors. Passing target sequences from both mates were required to agree. Analyses retained only read pairs with an observable tigRNA matching the assigned construct exactly. Passing pairs underwent an independent Bowtie2 audit using --very-sensitive-local --no-mixed --no-discordant. Quantification used barcode-assigned alleles globally aligned to their 82-nt references with Biopython PairwiseAligner (match +2, mismatch −3, gap opening −7, gap extension −1). The first optimal alignment was used, with ambiguous placements flagged. Insertions anchored within and deletions overlapping reference intervals were scored using zero-based, half-open coordinates. Alleles with ≥13 aligned mismatches within this window were excluded. Indel frequency was the percentage of scored exact-guide pairs containing insertions and/or deletions, counting combined events once. Replicate agreement was evaluated using Pearson and Spearman correlations across coverage thresholds. Sequence analyses required ≥100 scored pairs per replicate and retained one construct per unique 18-nt target, selected by highest minimum replicate coverage. Editing was summarized as the equal-weight mean of replicate percentages. Motif associations were evaluated using descriptive contrasts and regression adjusting for nucleotide identities across the reference and log10 replicate coverage. Related-sequence groups—linked by shared 9-nt target halves, ≤3 target mismatches, or shared canonical 24-mers—were used for bootstrap intervals, clustered standard errors, and cross-validation. Position-specific and cross-half contributions were estimated using scikit-learn ridge regression, selecting regularization from 10, 100, 1,000, and 10,000 by five-fold grouped cross-validation. Benjamini–Hochberg correction was applied within tested feature families.

### High throughput RNA extraction and RT-qPCR

From 24-well cell culture plates, the media was aspirated and adherent cells were resuspended in 200 μL of 1 x PBS pH 7.4, RNase-free (Thermo Fisher Scientific, AM9625). Total RNA was purified using a KingFisher Presto system (Thermofisher) with SeraSil-Mag™ 400 magnetic beads (Cytiva, Cat# 29357369) and homemade custom lysis and wash buffers. Extracted nucleic acids were treated with DNase I for 30 minutes at 37 °C.RNA was subsequently re-purified using homemade magnetic bead solution based on Sera-Mag SpeedBead carboxylate-modified magnetic particles (Cytiva, Cat #65152105050250). RNA yield and purity were verified across a representative subset of samples using a NanoDrop One Microvolume UV-Vis Spectrophotometer (Thermo Scientific).

Target transcript and endogenous GAPDH reference RNA were simultaneously quantified via multiplexed one-step RT-qPCR using the Luna Universal Probe One-Step RT-qPCR Kit (New England Biolabs, E3006). Reactions were prepared as 22 μL master mixtures containing 20 μL of RT-qPCR reaction mix and 2 μL of purified total RNA and then split into 10 μL technical duplicates. Target transcripts were detected using a 5’ FAM TaqMan probe (Thermo Fisher Scientific, Cat#450025; Supplementary Table). GAPDH mRNA was amplified as an internal reference using a VIC-labeled, primer-limited endogenous control assay (Applied Biosystems, Cat# 4310884E). Plates were sealed with optical adhesive film and thermocycled on a QuantStudio 6 Pro Real-Time PCR System (Applied Biosystems). Thermal cycling conditions consisted of reverse transcription at 55 °C for 10 min, initial denaturation at 95 °C for 1 min, followed by 40 cycles of denaturation at 95 °C for 10 s and combined annealing/extension with optical fluorescence acquisition at 60 °C for 1 m. For each sample, CT values across technical duplicates were averaged, and duplicate pairs exhibiting a |ΔCT| ≥ 1 in either target or GAPDH were excluded from analysis. Target CT values were normalized to GAPDH to yield ΔCT values and subsequently calibrated against the mean ΔCT of the non-targeting control replicates to calculate ΔΔCT. For TIGRa, fold activation was calculated using the 2^-ΔΔCT^ method and quantification relative to WT was done in ΔCT space prior to exponential scaling. For TIGRi, knockdown efficiency was calculated as 1 - 2^-ΔΔCT^, with negative values floored to 0%.

### RNAseq

Cell samples in 1x DNA/RNA shield buffer (Zymo, #R1200-25) were submitted to Plasmidsaurus for RNA sequencing and primary processing. Provider-generated gene-count matrices were analyzed separately for the TTN-targeting TIGRa and PCSK9-targeting TIGRi experiments, with three biological replicates per condition. Differential expression relative to matched non-targeting controls was assessed using DESeq2 v1.38.345 in R v4.2.2 with a treatment-group design and median-ratio normalization. Fractional unnormalized counts were rounded to the nearest integer, and genes with ≥10 counts in at least three samples were retained. All samples were included in the primary analysis. Two-sided Wald-test P values were corrected using the Benjamini–Hochberg method within each comparison46; independent filtering was disabled. Volcano plots highlighted genes with adjusted P < 0.05 and |log₂ fold change| ≥ 1. Sample relationships were evaluated by principal-component analysis of variance-stabilized counts and expression correlations. Sensitivity analyses assessed count rounding and exclusion of the lowest-depth sample.

### Western Blotting

Cells were harvested and lysed in 200 µL of mammalian cell lysis buffer (GoldBio, #GB-180-100). Cellular debris was removed by centrifugation at 16,000 × g for 15 min at 4 °C, and the resulting protein-containing supernatants were subjected to polyacrylamide gel electrophoresis (PAGE Bis-Tris 4-20% gradient; GenScript, #M00657). Separated proteins were transferred onto blotting membranes (Thermo Fisher Scientific, #IB301001) using the iBlot 2 Dry Blotting System. Membranes were incubated with the appropriate primary antibodies, followed by IRDye 680RD - or IRDye 800CW-conjugated secondary antibodies (LI-COR Biosciences). Near-infrared fluorescence signals were detected using an Odyssey CLx Imaging System (LI-COR Biosciences). Immunoblot images were analyzed by ImageJ.

### Adeno-associated virus (AAV) production, purification, and titration

Recombinant adeno-associated virus (rAAV) particles were produced using a triple-plasmid transfection system at two production scales: five 150-mm tissue culture dishes or a NEST five-layer cell culture flask (Bioland LLC, #731002). AAV serotypes 2, 6, and 8 were generated by co-transfecting the corresponding packaging plasmids pAAV2/2, pAAV2/6, or pAAV2/8, and pAdelta6 (Addgene plasmid #232199 is a gift from Melina Fan & Addgene Research Program; Addgene plasmid #240485 is Meghan Rego & Addgene Research Program, Addgene plasmid #112864 and #112867 is a gift from James M. Wilson) and transfer plasmids encoding active TasR, TIGRi, or TIGRa at a mass ratio of 1:1:1. Transfections were performed using PEI STAR (Tocris Bioscience) at a ratio of 2 µL transfection reagent per 1 µg total plasmid DNA in D10 medium consisting of high-glucose Dulbecco’s modified Eagle medium (DMEM) supplemented with 10% fetal bovine serum (FBS) and 1× penicillin–streptomycin. At 12 h post-transfection, the culture medium was replaced with AAV production medium comprising low-glucose DMEM (1 g/L glucose), 0.1 M sorbitol, 10 mM HEPES, 1× GlutaMAX, 0.075% sodium bicarbonate, 1× non-essential amino acids, and 1% FBS, adjusted to pH 8.3.

Viral particles were collected at serotype-specific time points, with AAV2 harvested at 72 h and AAV6 and AAV8 harvested at 120 h post-transfection. For AAV2 and AAV6 preparations, both culture supernatants and producer cells were collected to maximize viral recovery, whereas AAV8 particles were recovered exclusively from the culture supernatant. Harvested cells were disrupted using AAV-MAX lysis buffer, and viral particles present in the cellular lysates and/or culture supernatants were concentrated using a polyethylene glycol 8000 (PEG8000)-based precipitation procedure. Concentrated viral preparations were subsequently treated with DNase I at 37 °C for 1 h to remove residual nucleic acids. Following nuclease treatment, AAV preparations were further purified and concentrated using 100-kDa molecular weight cutoff Amicon centrifugal filters (Sigma-Aldrich). Viral samples were buffer-exchanged into a formulation containing 1× phosphate-buffered saline (PBS), 35 mM additional NaCl (172 mM final NaCl concentration), 0.001% Pluronic F-68, and 5% glycerol. Purified AAV preparations were quantified using the qPCR AAV Titer Kit (Applied Biological Materials, #G931), divided into aliquots, and stored at −80 °C until use.

### AAV transduction of HEK293T, AML12, and primary fibroblast cells

HEK293T, AML12, and primary fibroblast cells were transduced with recombinant AAV serotypes 2, 6, or 8 carrying expression cassettes encoding active TasR, TIGRi, or TIGRa. For transduction, AAV particles were diluted in the corresponding cell culture medium supplemented with 1% fetal bovine serum (FBS) and added directly to the cells. At 12 h post-transduction, the virus-containing medium was replaced with complete growth medium supplemented with 10% FBS for HEK293T and AML12 cells or 20% FBS for primary fibroblasts. Transduced cells were subsequently maintained under standard culture conditions until the indicated experimental endpoints. For TIGRi- and TIGRa-mediated transcriptional modulation, cells were collected at 5 days post-transduction for RNA isolation and reverse transcription quantitative PCR (RT–qPCR) analysis or at 7 days post-transduction for protein extraction and Western blot analysis. For experiments involving catalytically active TasR, cells were harvested at 7 days post-transduction for downstream analysis of genome-editing activity.

## Competing interests

J.E.T. is a scientific advisor for Prolific Machines and Nereid Therapeutics. The authors have also submitted a provisional patent application related to the engineered TasR. B.A. is/was an advisory board member with financial interest in Arbor Biotechnologies and Tessera Therapeutics. The remaining authors declare no conflicts of interest.

## Author Contributions

Conceptualization, L.T.N., E.I., Q.C., C.M., J.E.T.; Methodology, L.T.N., E.I., Q.C., Y.J., X.G., S.C.S., B.A., C.M., J.E.T.; Investigation, L.Z., L.T.N., K.M.G., C.M., J.E.T.; Funding, L.T.N., C.M., J.E.T.; Writing and Editing, all authors; Supervision, C.M., J.E.T.

## Acknowledgements

We thank all members of the Adamson, Toettcher and Myhrvold labs for helpful discussions. This work was supported by the Omenn-Darling Bioengineering Institute and the Charles H. Revson Foundation Senior Fellowship in Biomedical Science (to L.T.N.), the National Institutes of Health grants R01GM144362 and U01DK127429 (to J.E.T.), R01AI182281 (to C.M.), as well as a Princeton AI Lab Seed Grant 2025-74 (to C.M. and J.E.T.). Research in the Adamson lab was supported by the National Institutes of Health (NIH) under award numbers R35GM138167 and RM1HG009490, Ludwig Cancer Research, and Princeton University. Y.J. was supported by the George B. Rathmann *51 Graduate Fellowship and the James Mi *91 and Teresa Mi S *91 Graduate Fellowship from Princeton University. S.C.S is supported by the NIH F31 fellowship (F31HD113443).

X.G. were supported by a fellowship provided by the China Scholarship Council (CSC), based on the April 2015 Memorandum of Understanding between the CSC and Princeton University. We are also grateful for the Department of Molecular Biology, Omenn-Darling Bioengineering Institute, the Genomic Core at Princeton University for their support.

## References

1. Gillmore, J. D. et al. CRISPR-Cas9 In Vivo Gene Editing for Transthyretin Amyloidosis. N. Engl. J. Med. 385, 493–502 (2021).

2. Fontana, M. et al. CRISPR-Cas9 Gene Editing with Nexiguran Ziclumeran for ATTR Cardiomyopathy. N. Engl. J. Med. 391, 2231–2241 (2024).

3. Cohn, D. M. et al. CRISPR-Based Therapy for Hereditary Angioedema. N. Engl. J. Med. 392, 458–467 (2025).

4. Perez-Pinera, P. et al. RNA-guided gene activation by CRISPR-Cas9–based transcription factors. Nat. Methods 10, 973–976 (2013).

5. Qi, L. S. et al. Repurposing CRISPR as an RNA-Guided Platform for Sequence-Specific Control of Gene Expression. Cell 152, 1173–1183 (2013).

6. Nuñez, J. K. et al. Genome-wide programmable transcriptional memory by CRISPR-based epigenome editing. Cell 184, 2503–2519.e17 (2021).

7. Ma, Y. et al. Engineering challenges and translational opportunities in emerging gene delivery platforms. *Nat*. Biomed. Eng. 10, 1060–1083 (2026).

8. Ran, F. A. et al. In vivo genome editing using Staphylococcus aureus Cas9. Nature 520, 186–191 (2015).

9. Jinek, M. et al. A Programmable Dual-RNA–Guided DNA Endonuclease in Adaptive Bacterial Immunity. Science 337, 816–821 (2012).

10. Villiger, L. et al. Treatment of a metabolic liver disease by in vivo genome base editing in adult mice. Nat. Med. 24, 1519–1525 (2018).

11. Davis, J. R. et al. Efficient prime editing in mouse brain, liver and heart with dual AAVs. Nat. Biotechnol. 42, 253–264 (2024).

12. Maddalena, A. et al. Triple Vectors Expand AAV Transfer Capacity in the Retina. Mol. Ther. 26, 524–541 (2018).

13. Sousa, A. A. et al. In vivo prime editing rescues alternating hemiplegia of childhood in mice. Cell 188, 4275–4294.e23 (2025).

14. Truong, D.-J. J. et al. Development of an intein-mediated split–Cas9 system for gene therapy. Nucleic Acids Res. 43, 6450–6458 (2015).

15. Marquart, K. F. et al. Effective genome editing with an enhanced ISDra2 TnpB system and deep learning-predicted ωRNAs. Nat. Methods 21, 2084–2093 (2024).

16. Ma, S. et al. hpCasMINI: An engineered hypercompact CRISPR-Cas12f system with boosted gene editing activity. Nat. Commun. 16, 5001 (2025).

17. Engineered Un1Cas12f1 with boosted gene-editing activity and expanded genomic coverage | PNAS. https://www.pnas.org/doi/10.1073/pnas.2501292122.

18. Wu, Z. et al. Programmed genome editing by a miniature CRISPR-Cas12f nuclease. Nat. Chem. Biol. 17, 1132–1138 (2021).

19. Kim, D. Y. et al. Efficient CRISPR editing with a hypercompact Cas12f1 and engineered guide RNAs delivered by adeno-associated virus. Nat. Biotechnol. 40, 94–102 (2022).

20. Xu, X. et al. Engineered miniature CRISPR-Cas system for mammalian genome regulation and editing. Mol. Cell 81, 4333–4345.e4 (2021).

21. Walton, R. T., Christie, K. A., Whittaker, M. N. & Kleinstiver, B. P. Unconstrained genome targeting with near-PAMless engineered CRISPR-Cas9 variants. Science 368, 290–296 (2020).

22. Collias, D. & Beisel, C. L. CRISPR technologies and the search for the PAM-free nuclease. Nat. Commun. 12, 555 (2021).

23. Faure, G. et al. TIGR-Tas: A family of modular RNA-guided DNA-targeting systems in prokaryotes and their viruses. Science 388, eadv9789 (2025).

24. Liu, Z. et al. TIGRa: An ultra-compact programmable activator enabling multiplexed and efficient gene regulation. Cell Stem Cell 33, 1553–1566.e4 (2026).

25. Zhou, R. et al. Molecular basis of single-mismatch-induced nuclease-to-nickase conversion in TIGR–TasH. Nucleic Acids Res. 54, gkag743 (2026).

26. Yang, J. et al. Molecular basis for dual-spacer-guided target cleavage by the TIGR-TasH system. Mol. Cell 86, 1217–1229.e6 (2026).

27. Asymmetric DNA targeting by RNA-guided TIGR-Tas systems | bioRxiv. https://www.biorxiv.org/content/10.64898/2026.08.11.744272v1.

28. Jiang, K. et al. Rapid in silico directed evolution by a protein language model with EVOLVEpro. Science 387, eadr6006 (2025).

29. Altae-Tran, H. et al. The widespread IS200/IS605 transposon family encodes diverse programmable RNA-guided endonucleases. Science 374, 57–65 (2021).

30. Zetsche, B. et al. Cpf1 Is a Single RNA-Guided Endonuclease of a Class 2 CRISPR-Cas System. Cell 163, 759–771 (2015).

31. Sasnauskas, G. et al. TnpB structure reveals minimal functional core of Cas12 nuclease family. Nature 616, 384–389 (2023).

32. Jumper, J. et al. Highly accurate protein structure prediction with AlphaFold. Nature 596, 583–589 (2021).

33. Cirincione, A. et al. A benchmarked, high-efficiency prime editing platform for multiplexed dropout screening. Nat. Methods 22, 92–101 (2025).

34. Rouet, P., Smih, F. & Jasin, M. Introduction of Double-Strand Breaks into the Genome of Mouse Cells by Expression of a Rare-Cutting Endonuclease. Mol. Cell. Biol. 14, 8096–8106 (1994).

35. van Overbeek, M. et al. DNA Repair Profiling Reveals Nonrandom Outcomes at Cas9-Mediated Breaks. Mol. Cell 63, 633–646 (2016).

36. Shen, M. W. et al. Predictable and precise template-free CRISPR editing of pathogenic variants. Nature 563, 646–651 (2018).

37. Allen, F. et al. Predicting the mutations generated by repair of Cas9-induced double-strand breaks. Nat. Biotechnol. 37, 64–72 (2019).

38. Alerasool, N., Segal, D., Lee, H. & Taipale, M. An efficient KRAB domain for CRISPRi applications in human cells. Nat. Methods 17, 1093–1096 (2020).

39. Konermann, S. et al. Genome-scale transcriptional activation by an engineered CRISPR-Cas9 complex. Nature 517, 583–588 (2015).

40. Gilbert, L. A. et al. CRISPR-Mediated Modular RNA-Guided Regulation of Transcription in Eukaryotes. Cell 154, 442–451 (2013).

41. Skopintsev, P. et al. Structure and evolution-guided design of minimal RNA-guided nucleases. Science 393, 313–318 (2026).

42. Chen, S., Zhou, Y., Chen, Y. & Gu, J. fastp: an ultra-fast all-in-one FASTQ preprocessor. Bioinformatics 34, i884–i890 (2018).

43. Clement, K. et al. CRISPResso2 provides accurate and rapid genome editing sequence analysis. Nat. Biotechnol. 37, 224–226 (2019).

44. Zuris, J. A. et al. Cationic lipid-mediated delivery of proteins enables efficient protein-based genome editing in vitro and in vivo. Nat. Biotechnol. 33, 73–80 (2015).

45. Love, M. I., Huber, W. & Anders, S. Moderated estimation of fold change and dispersion for RNA-seq data with DESeq2. Genome Biol. 15, 550 (2014).

46. Benjamini, Y. & Hochberg, Y. Controlling the False Discovery Rate: A Practical and Powerful Approach to Multiple Testing. J. R. Stat. Soc. Ser. B Methodol. 57, 289–300 (1995).

