## Supplementary Information for "Rational Design and Machine Learning-Guided Engineering of a Hypercompact, PAM-Independent TIGR-Tas For Versatile Genome Engineering and Gene Regulation"

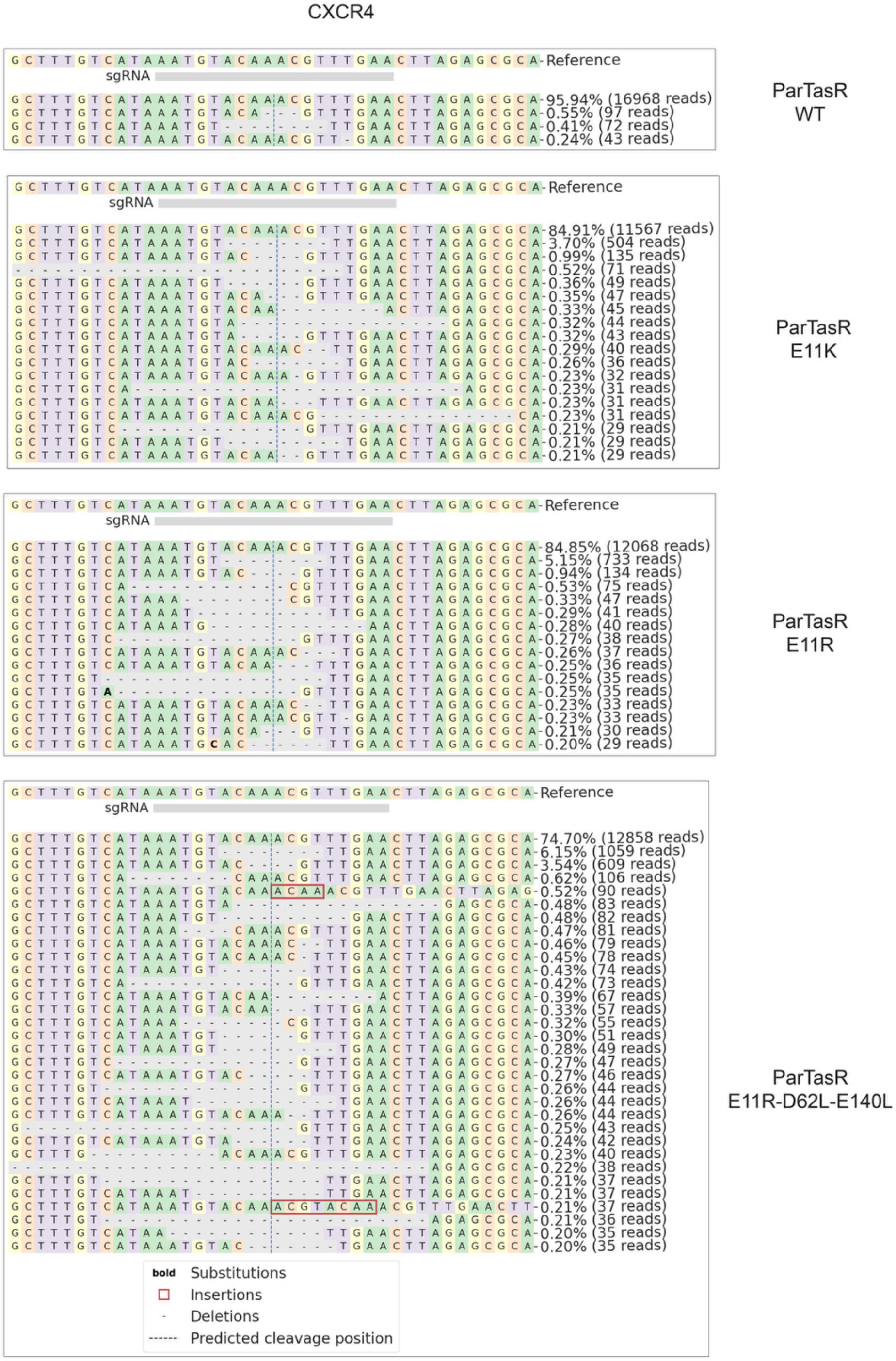


**Figure S1. Engineered ParTasR variants exhibit enhanced editing efficiency.** Representative amplicon sequencing results showing the distribution of indel events generated by wild-type (WT) ParTasR, ParTasR E11R, and the triple mutant ParTasR E11R–D62L–E140L at the target locus *CXCR4*. Sequencing reads are aligned to the reference sequence, with the tigRNA-targeting region indicated by a gray bar. Individual sequence patterns are displayed alongside their relative frequencies and corresponding read counts.

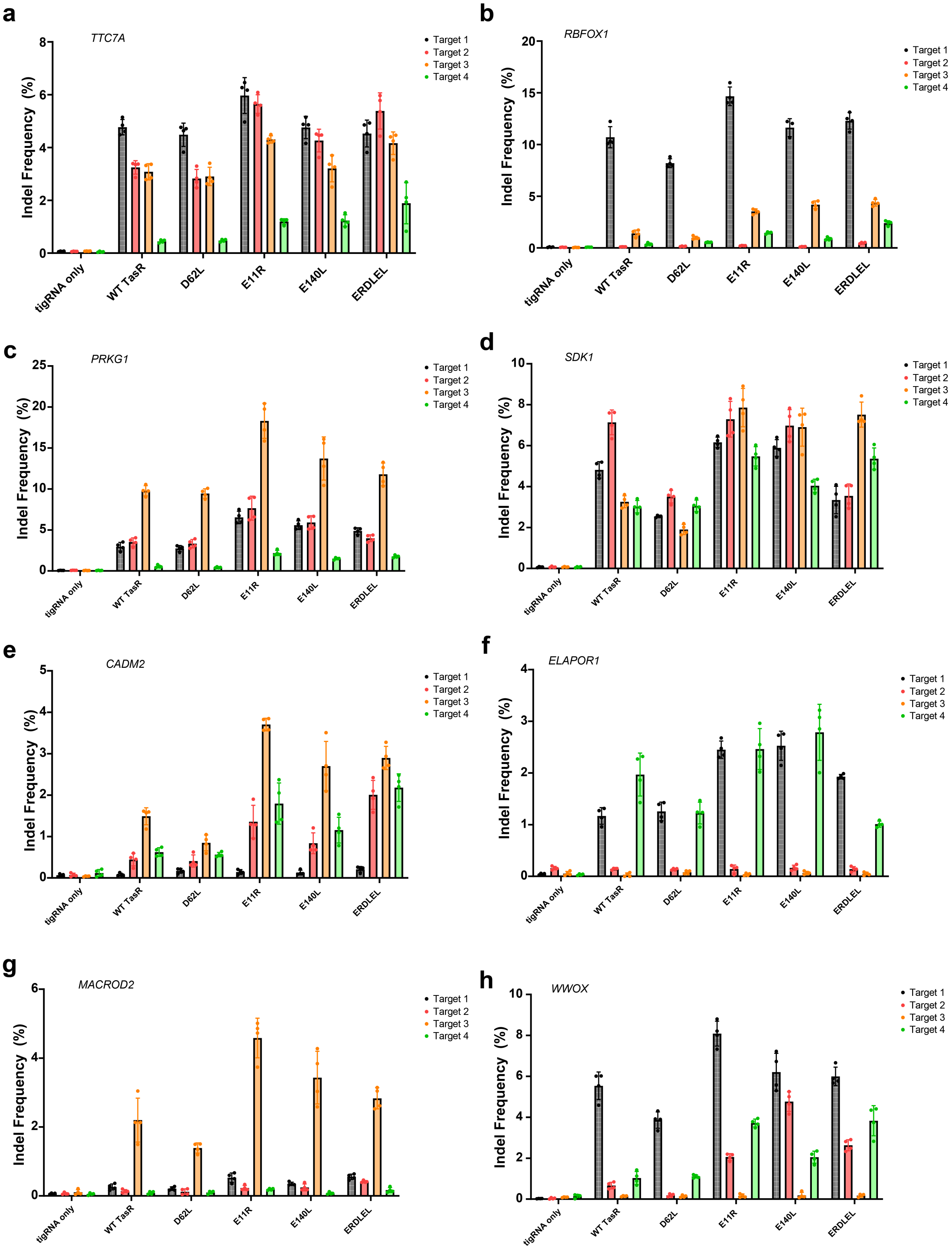


a
TTC7A
Indel Frequency (%)
0 2 4 6 8
tigRNA only
WT TasR
D62L
E11R
E140L
ERDLEL
Target 1
Target 2
Target 3
Target 4

b
RBFOX1
Indel Frequency (%)
0 5 10 15 20
tigRNA only
WT TasR
D62L
E11R
E140L
ERDLEL
Target 1
Target 2
Target 3
Target 4

c
PRKG1
Indel Frequency (%)
0 5 10 15 20 25
tigRNA only
WT TasR
D62L
E11R
E140L
ERDLEL
Target 1
Target 2
Target 3
Target 4

d
SDK1
Indel Frequency (%)
0 2 4 6 8 10
tigRNA only
WT TasR
D62L
E11R
E140L
ERDLEL
Target 1
Target 2
Target 3
Target 4

e
CADM2
Indel Frequency (%)
0 1 2 3 4 5
tigRNA only
WT TasR
D62L
E11R
E140L
ERDLEL
Target 1
Target 2
Target 3
Target 4

f
ELAPOR1
Indel Frequency (%)
0 1 2 3 4
tigRNA only
WT TasR
D62L
E11R
E140L
ERDLEL
Target 1
Target 2
Target 3
Target 4

g
MACROD2
Indel Frequency (%)
0 2 4 6
tigRNA only
WT TasR
D62L
E11R
E140L
ERDLEL
Target 1
Target 2
Target 3
Target 4

h
WWOX
Indel Frequency (%)
0 2 4 6 8 10
tigRNA only
WT TasR
D62L
E11R
E140L
ERDLEL
Target 1
Target 2
Target 3
Target 4

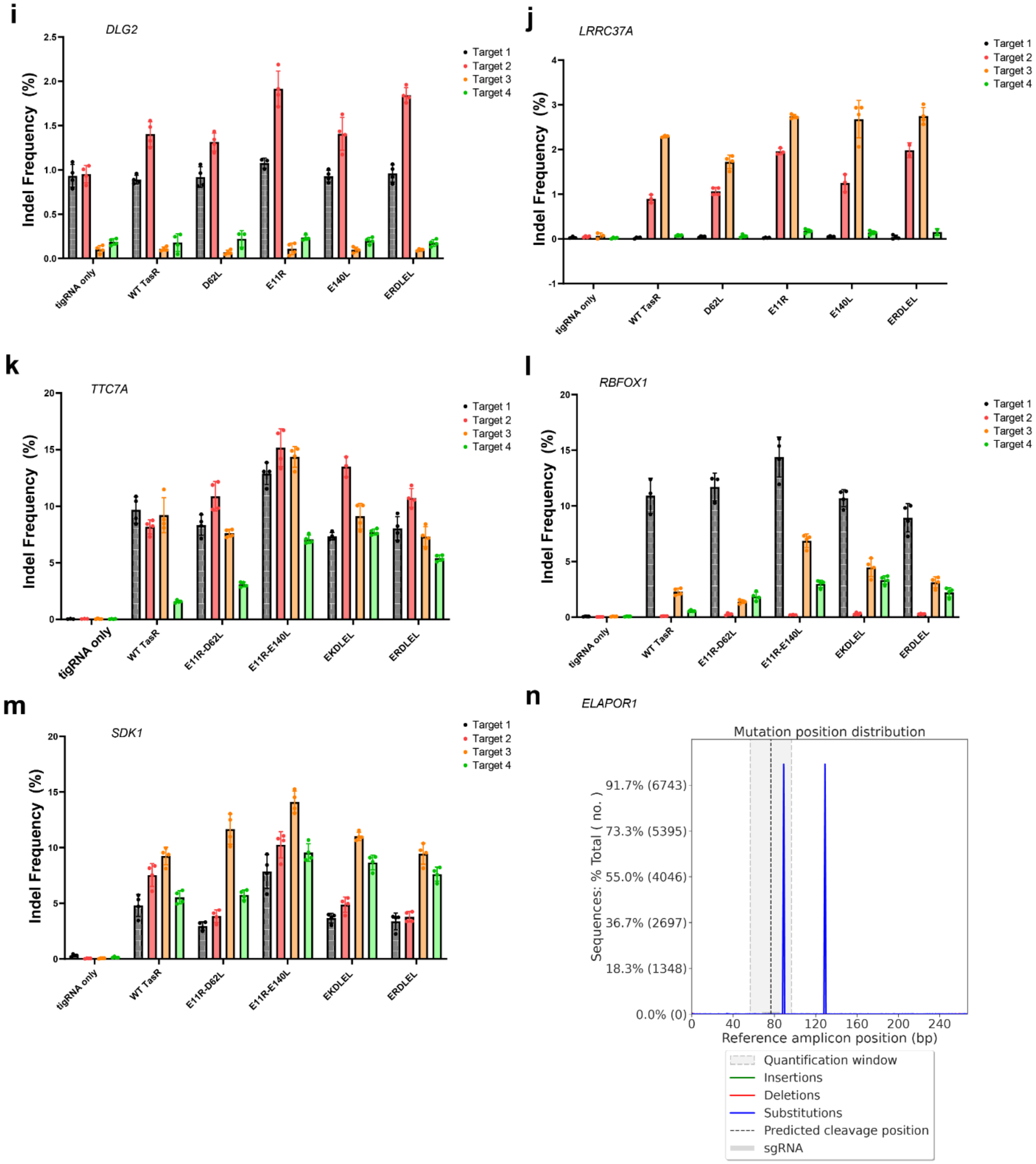


**Figure S2. Comprehensive genome-editing evaluation of engineered ParTasR variants across 40 endogenous target sites spanning 10 human genes.** (**a–j**) Genome-editing efficiencies of wild-type (WT) ParTasR, single mutants (D62L, E11R, and E140L), and the E11R–D62L–E140L triple mutant (ERDLEL) compared with a tigRNA-only control across four independent target sites (Target 1–4) per gene at (**a**) *TTC7A*, (**b**) *RBFOX1st*, (**c**) PRKG1, (**d**) *SDK1*, **(e)** *CADM2*, (**f**) *ELAPOR1*, (**g**) *MACROD2*, (**h**) *WWOX*, (**i**) *DLG2*, and (**j**) *LRRC37A*. (**k–m**) Genome-editing efficiencies of WT ParTasR, double mutants (E11R–D62L and E11R–E140L), and triple mutants (E11K–D62L–E140L [EKDLEL] and E11R–D62L–E140L [ERDLEL]) compared with a tigRNA-only control across four target sites (Target 1–4) per gene at (**k**) *TTC7A*, (**l**) *RBFOX1*, and (**m**) *SDK1*. (**n**) Representative Crispresso2 mutation position distribution for a tigRNA only control at *ELAPOR1* reveals single nucleotide polymorphisms (SNPs) at Target 2 and Target 3. SNPs were also present at *MACROD2* Target 1and *LRRC37A* Target 2. Editing efficiencies were quantified by targeted amplicon sequencing in HEK293T cells and expressed as the percentage of reads containing insertions or deletions (indels). Sites containing SNPs or wild-type ParTasR indel frequencies less than 0.25% were excluded from the aggregate quantitative analysis in Fig. 2k. Individual data points represent independent biological replicates; bars indicate mean values, and error bars indicate ±SD.

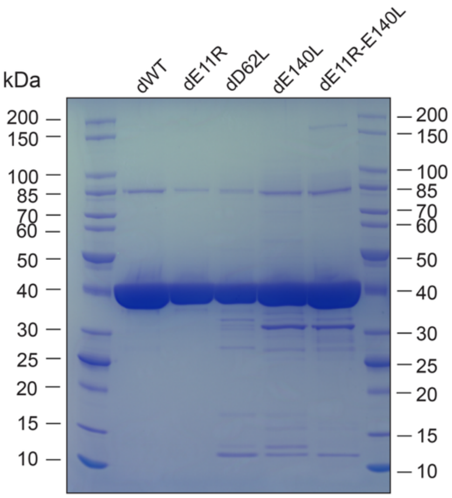


**Figure S3. Purification of catalytically inactive ParTasR (dTasR) variants.** (**a**) SDS–PAGE analysis of purified recombinant nuclease-inactive wild-type ParTasR (dWT) and engineered dTasR variants (dE11R, dD62L, dE140L, and dE11R–E140L). Proteins were resolved by SDS–PAGE alongside molecular weight markers (kDa) and visualized by Coomassie staining. Prominent bands migrating at approximately 40 kDa correspond to the expected molecular weight of ParTasR, confirming successful recombinant expression and purification of all tested dTasR variants.

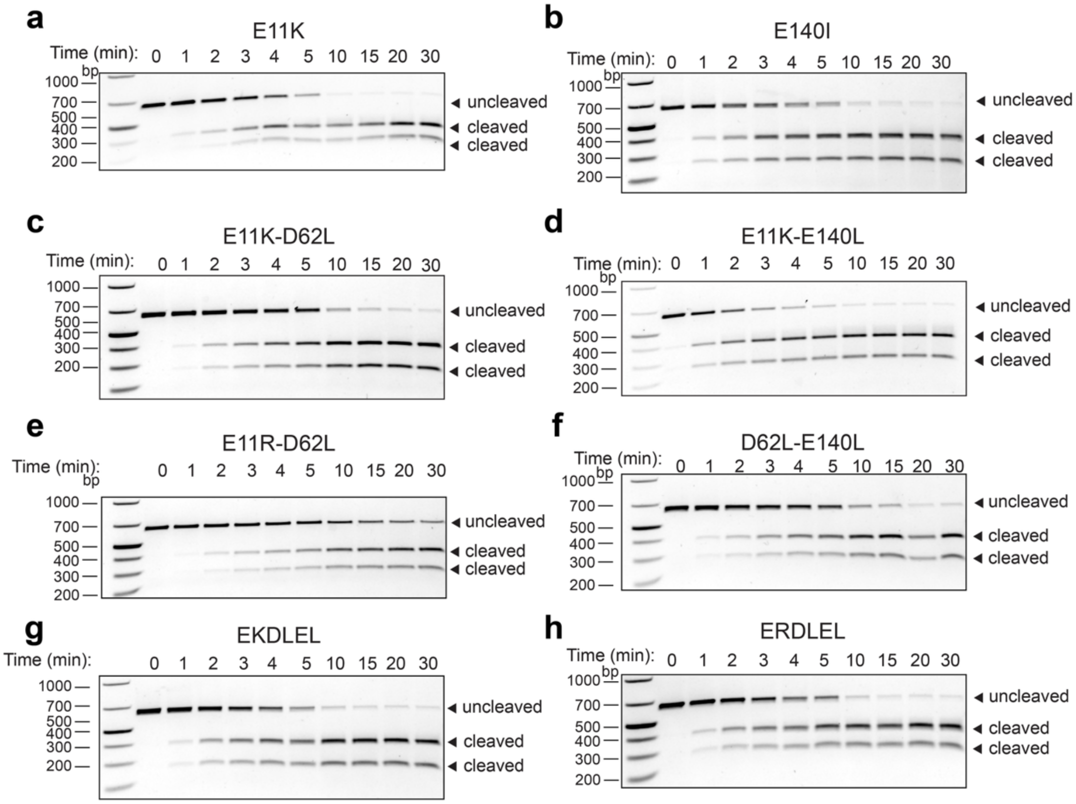



**Figure S4. Time-resolved DNA cleavage assays of engineered ParTasR variants.** (a–h) Representative gel electrophoresis images showing the time-dependent cleavage of double-stranded DNA substrates by engineered ParTasR variants: (a) E11K, (b) E140I, (c) E11K–D62L, (d) E11K–E140L, (e) E11R–D62L, (f) D62L–E140L, (g) EKDLEL, and (h) ERDLEL. Cleavage reactions were sampled at the indicated time points (0, 1, 2, 3, 4, 5, 10, 15, 20, and 30 min) and analyzed by gel electrophoresis. The upper band corresponds to uncleaved DNA substrate, whereas the two lower bands represent cleavage products. For each variant, the time-resolved cleavage assay was repeated three times.

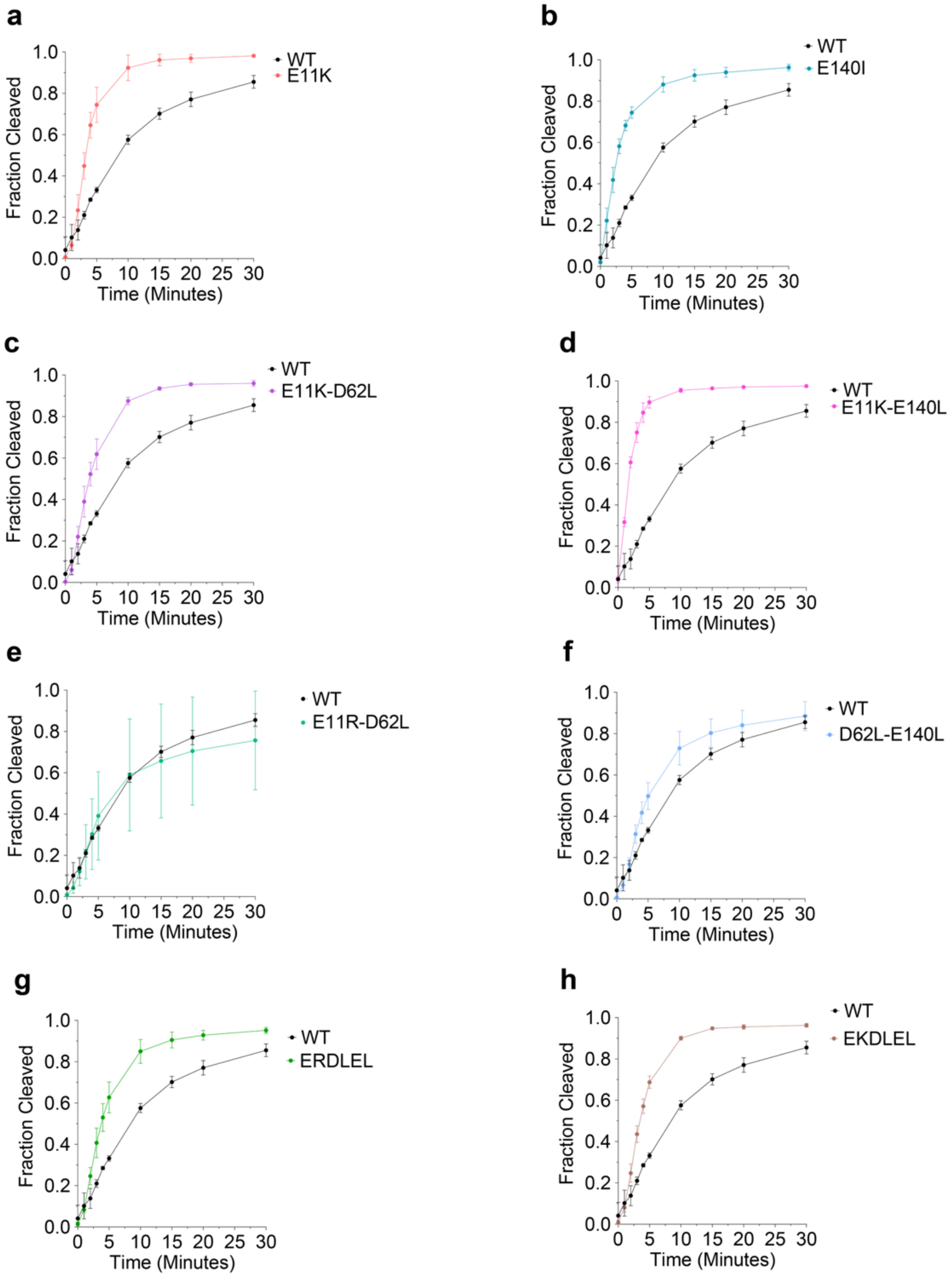



**Figure S5. Quantitative analysis of DNA cleavage kinetics for engineered ParTasR variants.** (a–h) Time-dependent quantification of DNA cleavage by engineered ParTasR variants compared with wild-type (WT) ParTasR: (a) E11K, (b) E140I, (c) E11K–D62L, (d) E11K–E140L, (e) E11R–D62L, (f) D62L–E140L, (g) ERDLEL, and (h) EKDLEL. The fraction of DNA substrate cleaved was determined from gel-based cleavage assays and plotted as a function of reaction time (0–30 min). WT ParTasR is shown in black, and engineered variants are indicated by colored curves. Several engineered variants exhibit accelerated DNA cleavage relative to WT, whereas others display comparable or reduced cleavage activity, highlighting the variant-dependent effects of combining individual mutations. Error bars indicate ±SD where each line is the mean value at each time point.

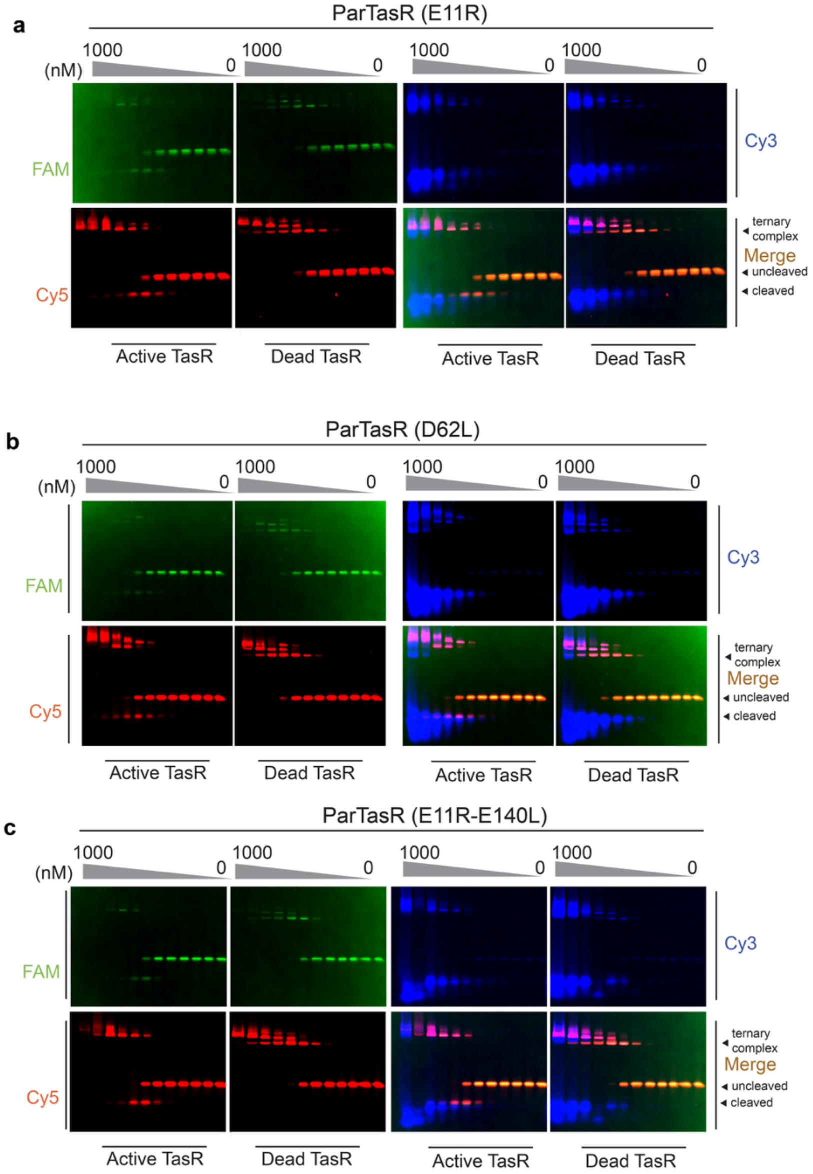


**Figure S6. Electrophoretic mobility shift assays reveal DNA binding and cleavage activities of engineered ParTasR variants.** (a–c) Representative electrophoretic mobility shift assays (EMSAs) comparing the DNA-binding and cleavage behaviors of catalytically active and nuclease-inactive (dead) ParTasR variants: (a) E11R, (b) D62L, and (c) E11R–E140L. Increasing concentrations of ParTasR ribonucleoprotein complexes (0–1,000 nM) were incubated with fluorescently labeled double-stranded DNA substrates and analyzed by native gel electrophoresis. Fluorescence signals corresponding to FAM-labeled DNA (green), Cy5-labeled DNA (red), and Cy3-labeled tigRNA (blue) are shown individually and as merged images. The upper shifted species represent higher-molecular-weight complexes consistent with ternary ParTasR–tigRNA–DNA complex formation, whereas the lower bands correspond to uncleaved DNA and cleavage products, as indicated. Catalytically inactive ParTasR variants retain DNA-binding activity without detectable substrate cleavage, enabling visualization of stable ribonucleoprotein–DNA complexes. EMSA assay for each variant was repeated three times.

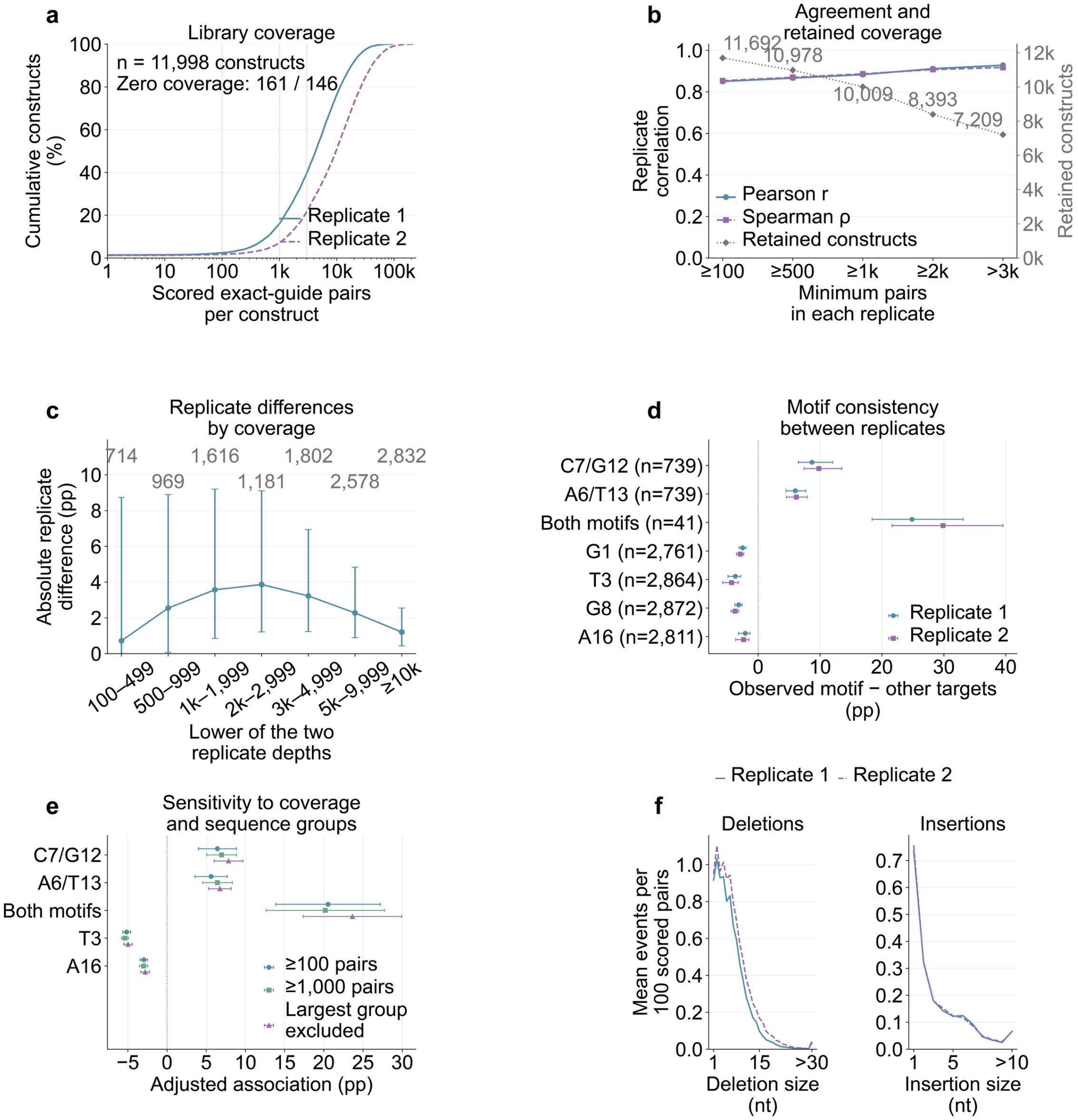


**Figure S7. Coverage, reproducibility, and robustness of the day 7 tigRNA–target screen.** Indel frequencies were calculated from scored read pairs assigned to the corresponding construct with an exact guide match. Read pairs containing insertions and/or deletions within the analysis window were classified as indel-positive; substitution-only reads were excluded from the indel numerator. The two experimental replicates are shown separately where indicated. pp is short for percentage points. (a) Library coverage. Cumulative distributions of scored exact-guide read pairs per construct for all 11,998 library constructs in replicate 1 (teal, solid line) and replicate 2 (purple, dashed line). Vertical dotted lines indicate coverage thresholds of 100, 1,000, and 3,000 pairs. Constructs with zero scored pairs—161 in replicate 1 and 146 in replicate 2—are included in the cumulative denominator but cannot be displayed at zero on the logarithmic horizontal axis. (b) Replicate agreement across coverage thresholds. Pearson correlation coefficient (r) and Spearman’s rank correlation coefficient (ρ) between replicate indel frequencies are shown for constructs meeting progressively stricter coverage requirements in both replicates. Thresholds are ≥100, ≥500, ≥1,000, ≥2,000, and >3,000 scored pairs per replicate. The gray dotted line and right-hand axis indicate the number of retained constructs, with counts annotated above or below the corresponding points. Pearson correlation coefficient increases from 0.850 at ≥100 pairs to 0.928 at >3,000 pairs, while the retained cohort decreases from 11,692 to 7,209 constructs. These nested subsets illustrate the trade-off between replicate agreement and library retention; they do not represent independent experiments. (c) Absolute replicate differences by coverage. Constructs with ≥100 scored pairs in both replicates were grouped into non-overlapping coverage bins using the lower of their two replicate depths. Points indicate the median absolute difference between replicate indel frequencies, and vertical bars span the interquartile range. Numbers above each bin indicate the number of constructs. Differences are expressed in percentage points. The bars describe variation among constructs rather than uncertainty in the median. (d) Consistency of observed sequence associations between replicates. Points show the difference in mean indel frequency between targets carrying the indicated sequence feature and all other eligible targets, calculated separately for each replicate. Positive values indicate higher observed editing among feature-bearing targets; negative values indicate lower editing. C7/G12 denotes C at target position 7 together with G at position 12, and A6/T13 denotes A at position 6 together with T at position 13. These two groups each include targets carrying both motifs; “Both motifs” identifies targets containing all four specified bases. G1, T3, G8, and A16 compare the indicated nucleotide with the other three nucleotides at that position. Analyses include 11,607 unique 18-nt target sequences with ≥100 scored pairs in both replicates, with one construct retained per target sequence based on the highest minimum replicate coverage. Each target contributes equally. Feature-positive sample sizes are shown beside the labels. Horizontal bars represent 95% percentile intervals from 1,000 bootstrap resamples of related-sequence groups. These are unadjusted, descriptive associations across library targets, not effects measured by introducing individual base substitutions. (e) Sensitivity of adjusted sequence associations to coverage and related-sequence representation. Conditional regression estimates are compared across the primary cohort with ≥100 scored pairs in both replicates, a stricter cohort with ≥1,000 pairs in both replicates, and the primary cohort after exclusion of its largest related-sequence group. Points indicate adjusted associations with the equal-weight mean of the two replicate indel frequencies; horizontal bars show approximate 95% confidence intervals calculated using sequence-group-clustered standard errors. Motif models account for additive nucleotide identities across the 82-nt reference and log-transformed coverage in both replicates. Focal-base models additionally use contrasts among the alternative nucleotides while accounting for other sequence positions and coverage. Related-sequence groups connect targets sharing a 9-nt target half, targets differing at no more than three positions within the 18-nt target, or references sharing a canonical 24-mer. The vertical dotted line marks zero association. These sensitivity analyses assess dependence on coverage and sequence-group composition; they do not constitute independent validation of causal design rules. (f) Insertion and deletion size distributions. Distributions of deletion lengths (left) and insertion lengths (right) were reconstructed separately for each replicate from exact-guide allele counts for the 11,692 constructs meeting the ≥100-pair requirement in both replicates. Alleles were globally aligned to their corresponding references using the original alignment scoring parameters. Insertions anchored within the scoring window and deletions overlapping that window were counted; deletion size represents the full event length. For each construct, events of a given size were divided by its total scored pairs and multiplied by 100, followed by equal-weight averaging across constructs. The terminal bins aggregate deletions >30 nt and insertions >10 nt. A read pair containing multiple events can contribute more than once, so the vertical axes report mean events per 100 scored pairs, rather than the percentage of indel-positive pairs. Deletion and insertion plots use different vertical scales. Reconstructed scored-pair and indel-positive-pair totals were verified against the original per-construct summaries. For (d) and (e), intervals are not adjusted for multiple comparisons. Sequence-group resampling or clustering accounts for related targets within the library and does not increase the number of experimental replicates. Target positions are numbered 1–18 in the 5′→3′ direction of the target sequence.

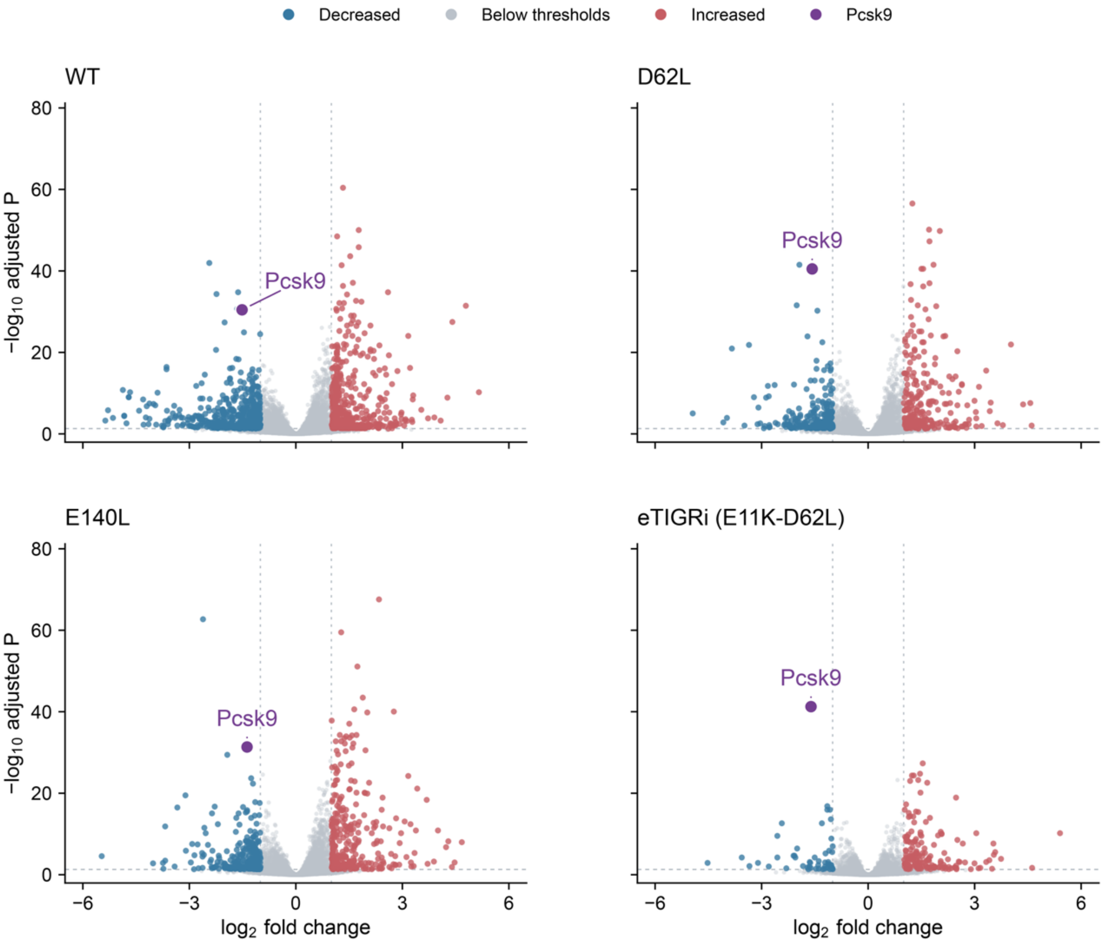


**Figure S8. Transcriptome-wide responses to AAV8-delivered, PCSK9-targeting TIGRi, accompanying Figure 7a,b.** Volcano plots show differential gene expression in AML12 cells treated with WT or engineered TIGRi variants versus non-targeting controls (n = 3 biological replicates per group). Each point represents a gene; blue and red indicate decreased and increased expression, respectively (Benjamini–Hochberg-adjusted $P < 0.05$ and $|\log_2 \text{ fold change}| \geq 1$), with *Pcsk9* highlighted in purple. Dashed lines mark these thresholds. Differential expression was assessed using DESeq2 two-sided Wald tests. Expression changes may reflect direct or indirect effects and do not establish off-target binding.

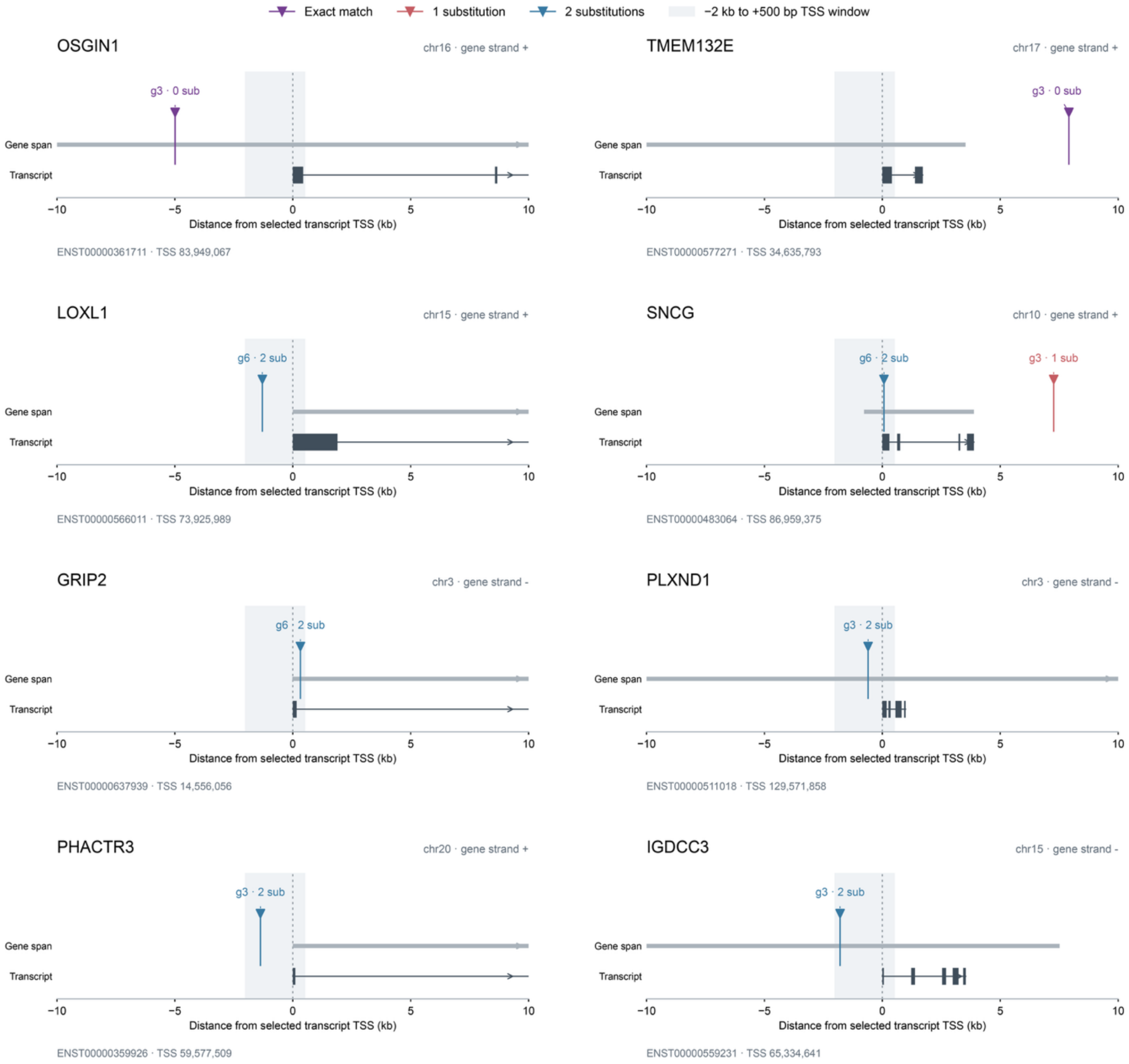



**Figure S9. Potential off-target loci associated with AAV2-delivered, TTN-targeting eTIGRa, accompanying Figure 7c-j).** Predicted tigRNA-matching sites are mapped relative to transcription start sites of eight RNA-seq candidate genes. Colors indicate zero, one, or two mismatches; shading marks the promoter window (−2 kb to +500 bp).
